# Valorizing biodiesel-derived crude glycerol through a thermoacidophilic archaeal cell factory

**DOI:** 10.64898/2026.12.10.772892

**Authors:** Carsten Gliszczynska-Schroeder, Clemens Rausch, Laura Kuschmierz, Xiaoxiao Zhou, Julian Quehenberger, Matthias Düker, Christopher Bräsen, Oliver Spadiut, Bettina Siebers

**Affiliations:** Molecular Enzyme Technology and Biochemistry (MEB), Environmental Microbiology and Biotechnology (EMB), Centre for Water and Environmental Research (CWE), Faculty of Chemistry, University of Duisburg-Essen, 45141 Essen, Germany; Research Division Integrated Bioprocess Development, Institute of Chemical, Environmental and Bioscience Engineering, TU Wien, 1060 Vienna, Austria; NovoArc GmbH, 1120 Vienna, Austria; KFS Biodiesel GmbH & Co.KG, 49661 Cloppenburg, Germany

## Abstract

Industrial side streams generated under harsh conditions may provide particularly suitable feedstocks for extremophilic cell factories. Here, we show that an acidic glycerol-rich stream from biodiesel processing supports high biomass formation and recombinant protein production in the thermoacidophilic archaeon Sulfolobus acidocaldarius after limited conditioning. Controlled repetitive-batch cultivation identified micronutrient availability as an important process parameter, with zinc availability contributing to growth limitation at high biomass concentrations. We further established a glycerol-responsive promoter that couples recombinant protein production directly to substrate utilization and demonstrated production of active archaeal enzymes β-galactosidase and trehalose glycosyltransferring synthase. Beyond recombinant proteins, the high biomass formation on glycerol provides a basis for valorizing distinctive archaeal products, including membrane-spanning tetraether lipids and valuable metabolites such as compatible solutes. Our findings link biodiesel side-stream valorization and thermoacidophilic archaeal biotechnology and illustrate how matching feedstock properties, extremophile physiology, process conditions, and distinctive products can open biotechnological opportunities complementary to established microbial cell factories.

**TECHNOLOGY READINESS:** The biotechnological potential of Sulfolobus acidocaldarius lies in matching industrial feedstocks with its thermoacidophilic physiology and the production of distinctive high-value biomolecules. The acidic glycerol-rich side stream generated during biodiesel production provides a suitable example: its properties are compatible with the cultivation conditions of S. acidocaldarius, allowing utilization after limited conditioning. The high biomass formation supported by glycerol is particularly attractive for biomass-associated products such as archaeal tetraether lipids (TELs), which are promising components of stable lipid-based delivery systems. In parallel, feedstock-compatible expression systems enable crude glycerol to support recombinant protein production. The glycerol-responsive Pglyc promoter directly couples expression to substrate utilization without requiring an additional inducer, whereas the pentose-inducible Para system provides independent control over protein production. Successful production of active heterologous archaeal enzymes and validation of crude glycerol utilization in laboratory-scale bioreactors support a technology readiness level of 3–4 (TRL 3–4).

Building on established genetic tools and larger-scale cultivation technologies, S. acidocaldarius offers opportunities for developing specialized archaeal cell factories that complement conventional bacterial and yeast production hosts. Its cellular environment may be particularly advantageous for producing archaeal proteins that are often difficult to obtain functionally in mesophilic organisms. The transition from batch to continuous cultivation in laboratory-scale bioreactors represents an important step towards sustained production at high cell densities and subsequent process intensification. Future efforts could combine optimized cultivation and expression strategies with metabolic engineering to enable, for example, the production of TELs with tailored molecular compositions, extremozymes, and valuable metabolites such as compatible solutes, potentially facilitating integrated biomass valorization. Further process development will focus on improving productivity, adapting cultivation to variable industrial feedstocks and establishing efficient product recovery. Ultimately, the combination of feedstock compatibility, extremophile physiology and distinctive products provides a promising foundation for sustainable archaeal biotechnology.

## INTRODUCTION

The transition towards a circular bioeconomy increasingly requires microbial production processes that exploit inexpensive and heterogeneous industrial side streams rather than relying on highly refined substrates. Crude glycerol (CG) is generated in large quantities as a major by-product of biodiesel production, with approximately 12 kg CG produced per 100 kg of biodiesel and an annual global biodiesel production of roughly 40 billion liters (Abdelrahman and Abo El-Khair 2025). While purified glycerol is an important feedstock for the food, pharmaceutical, cosmetic, and chemical industries, direct utilization of CG remains limited because its composition varies considerably and commonly includes residual methanol (MeOH), salts, soaps, free fatty acids (FFAs), and other organic impurities. The economic viability of refining CG is strongly influenced by feedstock quality, purification costs, and fluctuations in the market price of glycerol. Particularly low-grade streams may therefore have little or even negative economic value and require disposal at additional cost (Attarbachi, Kingsley, and Spallina 2024; Bansod, Ghasemzadeh, and D’Agostino 2025). Consequently, developing processes that bypass extensive purification and directly convert CG into higher-value products represents an attractive strategy for valorizing this abundant industrial side stream.

Microbial conversion offers a promising alternative to the purification of CG and has been explored in a broad range of bacteria (Chen et al. 2014; Wang et al. 2022; Yoshida et al. 2022; Ng et al. 2026), yeasts (Bhattacharyya et al. 2022; Tsirigka et al. 2023), and microalgae (Korozi et al. 2022). Depending on the organism and process, CG can serve as a feedstock for the production of biomass and a variety of value-added compounds, including organic acids (Chen et al. 2014; Li et al. 2018), alcohols (Saini et al. 2017; Wang et al. 2022), polyhydroxyalkanoates (Kumar et al. 2015; Li et al. 2023), microbial lipids (Tsirigka et al. 2023), and recombinant proteins (Bhattacharyya et al. 2022; Bianchi et al. 2024). To date, however, CG bioconversion has predominantly been investigated using mesophilic bacterial and eukaryotic production hosts. Its utilization by Archaea remains comparatively unexplored, with haloarchaea representing the few reported examples, primarily for the production of polyhydroxyalkanoates (Hermann-Krauss et al. 2013; Zhang et al. 2025; Weber et al. 2026). This raises the question whether archaeal hosts, occupying fundamentally different process windows, could broaden the biotechnological potential of CG.

Thermoacidophilic archaea are particularly interesting in this context because their physiology enables bioprocessing under conditions that substantially differ from those of established microbial cell factories. Cultivation at high temperature and low pH reduce contamination pressure and facilitate antibiotic-free cultivation, while elevated temperatures improve substrate solubility and facilitate the removal of volatile compounds (Quehenberger et al. 2017; Schocke, Bräsen, and Siebers 2019; Gallo, Imbimbo, and Aulitto 2024). Importantly, downstream processing of the glycerol-rich phase from biodiesel production can include recovery of residual MeOH for reuse and acidification to convert soaps into FFAs, which can subsequently be separated and further valorized (Buono et al. 2026). This leaves an acidic glycerol-rich fraction for which further purification may be economically unattractive (Figure 1). Such a stream may be intrinsically compatible with acidophilic cultivation, potentially avoiding neutralization and the associated consumption of base and increase in salt load. This compatibility between feedstock properties and cultivation conditions could reduce the additional processing required for biological conversion. Beyond these process-related features, archaeal hosts provide access to products associated with their distinctive cellular composition and adaptation to extreme environments, including specialized membrane lipids, extremozymes, and valuable metabolites such as compatible solutes, and may provide a suitable cellular environment for the production of archaeal proteins that are difficult to obtain functionally in conventional hosts (Straub et al. 2018; Rastädter et al. 2020; Scott, Williams, and Santangelo 2021; Kuschmierz et al. 2024). Rather than competing directly with established bacterial and yeast cell factories, thermoacidophilic archaea may therefore complement conventional production hosts in applications where their distinctive physiology and cellular processes, feedstock compatibility or product spectrum provides a specific technological advantage.

**Figure 1.**
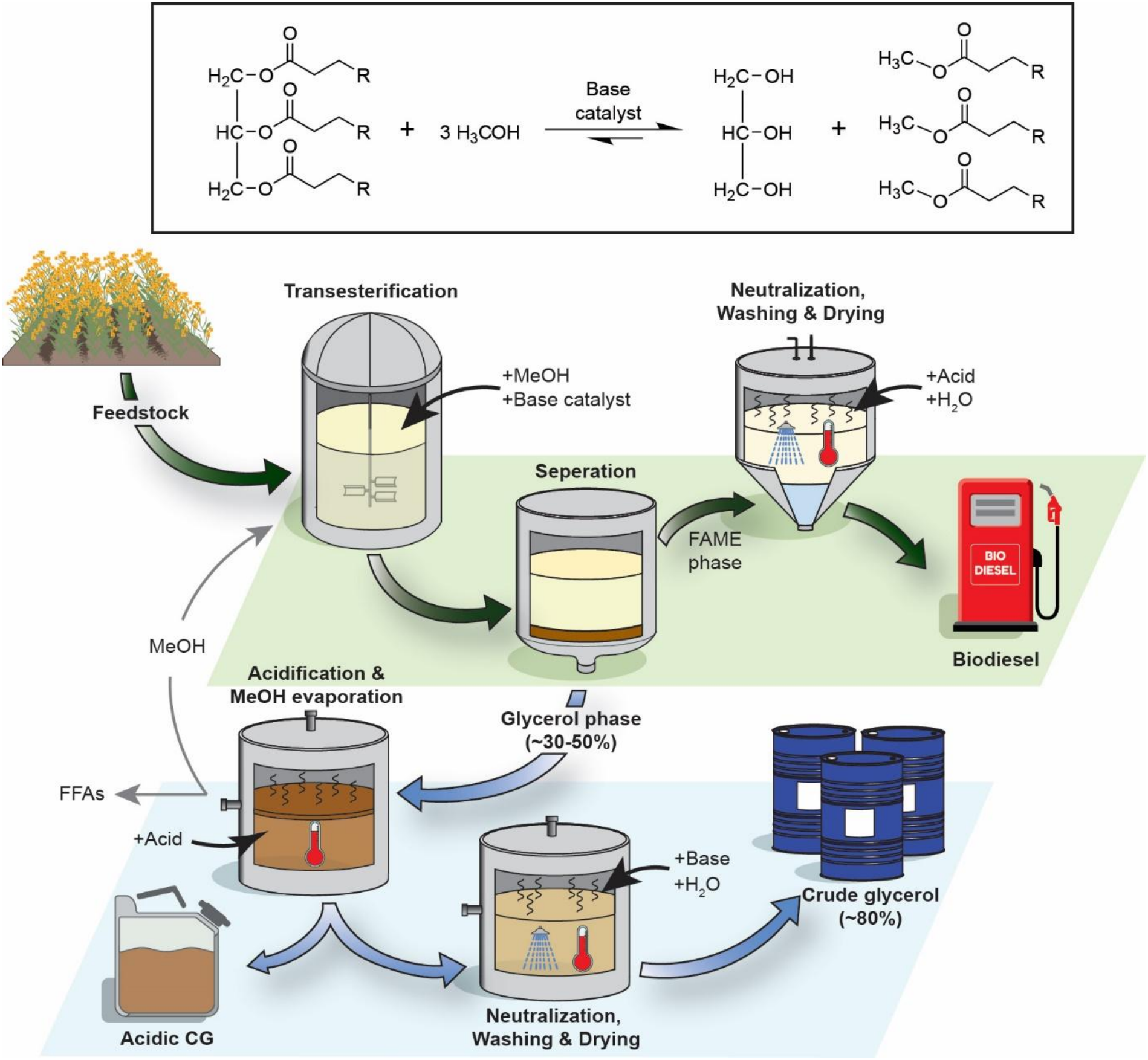
Schematic overview of biodiesel production and generation of the crude-glycerol side stream. Biodiesel is produced by base-catalyzed transesterification of triglycerides from vegetable oils or animal fats with an alcohol, typically methanol (MeOH), yielding fatty acid methyl esters (FAMEs) and glycerol. Following transesterification, the FAME-rich and glycerol-rich phases are separated. The FAME phase is neutralized, washed, and dried to obtain biodiesel. The glycerol-rich phase typically contains approximately 30–50% glycerol together with excess MeOH, catalyst, salts, and soaps. Acidification converts residual soaps into free fatty acids (FFAs), which separate from the glycerol-rich phase and can be recovered for further valorization. MeOH is subsequently removed and can be recycled to the transesterification process. The acidic CG sample used in this study was collected after acidification and MeOH removal. Further neutralization, washing and drying can yield crude glycerol (CG) containing approximately 80% glycerol for subsequent refining or alternative applications.

Among thermoacidophilic archaea, *Sulfolobus acidocaldarius* has emerged as a particularly well-developed model and potential production host. It grows optimally at approximately 75–80 °C and pH 2–3 and combines a comparatively stable genome with an expanding genetic toolbox for genome engineering and recombinant protein production (Wagner et al. 2012; Rastädter et al. 2021; Bost et al. 2023; Kuschmierz et al. 2024). In addition, *S. acidocaldarius* displays considerable metabolic versatility and can utilize a range of carbohydrates, peptides, amino acids, and fatty acids as carbon and energy sources (Bräsen et al. 2014; Wang et al. 2019; Lewis et al. 2021; Schmerling et al. 2024). Controlled cultivation has been established in batch and continuous bioreactor systems, and scale-up to pilot scale has demonstrated the feasibility of cultivating *S. acidocaldarius* at industrially relevant volumes (Rastädter et al. 2021; Rastädter et al. 2023). Together, these features provide a foundation for developing *S. acidocaldarius* as a thermoacidophilic production platform for thermostable enzymes and other high-value archaeal biomolecules. Of particular interest are its membrane-spanning tetraether lipids (TELs), whose distinctive molecular architecture provides high physicochemical stability under acidic conditions. These properties have stimulated their development as components of robust liposomal and lipid-nanoparticle formulations for drug and nucleic-acid delivery (Patel and Sprott 1999; Viktor Sedlmayr 2023).

Recently, we established glycerol as a sole carbon and energy source for *S. acidocaldarius* and identified the metabolic pathway underlying its utilization (Schmerling et al. 2025). In the glycerol-adapted strain *S. acidocaldarius* MW00G, glycerol supported particularly high biomass formation, a desirable property for bioprocesses in which biomass itself provides the source of the target product, as is the case for archaeal membrane lipids, or serves as the basis for the production of other cellular products. This finding creates an opportunity to connect the metabolic capabilities of a thermoacidophilic archaeal host with glycerol-rich industrial side streams. However, biodiesel-derived CG differs substantially from pure glycerol (PG) in composition and contains impurities that can interfere with microbial growth (Chatzifragkou et al. 2010; Venkataramanan et al. 2012; Kumar et al. 2019; Zhang et al. 2025). Whether *S. acidocaldarius* can utilize such heterogeneous glycerol streams, and to what extent they require conditioning before cultivation, has not been investigated.

Here, we investigated the acidic glycerol-rich fraction remaining after biodiesel downstream processing as a carbon and energy source for *S. acidocaldarius* and evaluated its suitability for biomass and recombinant protein production. We assessed the additional conditioning required for reproducible growth and compared growth performance on CG and PG in shake flasks and controlled 1 L bioreactor cultivations. During bioreactor cultivation, we further investigated medium limitations affecting glycerol-supported growth and evaluated targeted medium supplementation to improve cultivation performance. We further evaluated five expression systems to identify promoters suitable for recombinant protein production under CG growth conditions and validated protein production using the thermostable β-galactosidase LacS from *Saccharolobus solfataricus* and the thermostable glycosyltransferase TreT from *Thermoproteus tenax*. Our results demonstrate that this acidic glycerol-rich stream requires only limited additional conditioning to support growth and recombinant protein production in *S. acidocaldarius*, while optimization of medium composition further improves glycerol-supported cultivation. Together, these findings establish a direct link between biodiesel side-stream valorization and thermoacidophilic archaeal bioprocessing and provide a basis for the broader development of *S. acidocaldarius* as an archaeal production platform.

## RESULTS

### Minimal pretreatment of the acidic crude glycerol stream enables reproducible growth

The CG used in this study represents the acidic glycerol-rich fraction remaining after biodiesel downstream processing, including acidification and methanol (MeOH) recovery (Figure 1). The stream contained 35.9% (v/v) glycerol and 62.5% (v/v) water, together with residual MeOH (0.9% (w/v)), ash (2.49% (w/v)) and sodium (1.07% (w/v)), and had a pH of 1.8. Initial cultivation experiments with CG resulted in strong growth inhibition of the glycerol-adapted strain *S. acidocaldarius* MW00G (Schmerling et al. 2025). A distinct hydrophobic phase was present in the CG, consistent with residual FFAs remaining after industrial acidification and phase separation. The hydrophobic phase was removed by two consecutive phase-separation steps using a separatory funnel (Supplementary Figure 1). Following its removal, the resulting glycerol-rich fraction supported reproducible growth of *S. acidocaldarius* MW00G and was used for all subsequent experiments. Notably, no further purification or pH adjustment of the glycerol-rich fraction was required prior to its addition to the cultivation medium.

### *S. acidocaldarius* efficiently utilizes crude glycerol over a broad concentration range

To assess the utilization of pretreated CG by *S. acidocaldarius* MW00G, growth and glycerol consumption were monitored in parallel in shake-flask cultures at glycerol concentrations of 10 mM, 50 mM, and 100 mM, supplied either as CG or PG (Table 1, Figure 2). At 10 mM, growth and glycerol consumption were highly similar on CG and PG (Figure 2a). At 50 mM, CG also supported efficient growth and glycerol utilization, although a slight delay in both growth and substrate consumption was observed compared to PG (Figure 2b). Cultures reached a final dry cell weight (*DCW*) of 1.80 ± 0.23 g L⁻¹ on CG compared to 2.21 ± 0.03 g L⁻¹ on PG, with maximum specific growth rates (*µ_max_*) of 0.029 ± 1.2 x 10^-3^ h⁻¹and 0.032 ± 5 x 10^-4^ h⁻¹, respectively. At 100 mM, the delay in growth on CG became more pronounced and was accompanied by a corresponding delay in glycerol consumption (Figure 2c). Nevertheless, cultures ultimately reached a final biomass of 2.54 ± 0.02 g L⁻¹ on CG compared to 2.83 ± 0.17 g L⁻¹ on PG, and glycerol was almost completely consumed under both conditions. The effect at 100 mM was also reflected in *µ_max_*, which decreased from 0.031 ± 7 x 10^-4^ h⁻¹ on PG to 0.025 ± 7 x 10^-4^ h⁻¹ on CG. Thus, CG supported growth and glycerol utilization across the tested concentration range, but increasing CG concentrations resulted in a progressively greater delay in growth and substrate consumption. Based on the overall growth performance, 50 mM CG was selected for subsequent cultivation of *S. acidocaldarius* MW00G under controlled bioreactor conditions.

**Table 1.** Growth parameters of *S. acidocaldarius* MW00G in batch cultures with varying concentrations of pure glycerol (PG) and crude glycerol (CG). Values represent mean ± SD of three biological replicates.

| **Carbon source** |  | ***µ<sub>max</sub>***<br>**[h<sup>-1</sup>]** | **Dry cell weight (*DCW*)**<br>**[g L<sup>-1</sup>]** | **Molar growth yield**<br>**[g *DCW* mol<sup>-1</sup>]** | **Growth yield**<br>**[g *DCW* g<sup>-1</sup>]** |
|---|---|---|---|---|---|
| **PG** |  |  |  |  |  |
| **10 mM** | **[0.92 g/L]** | 0.03 ± 7 x 10<sup>-4</sup> | 0.48 ± 0.01 | 43.4 ± 1.3 | 0.47 ± 0.01 |
| **50 mM** | **[4.60 g/L]** | 0.032 ± 5 x 10<sup>-4</sup> | 2.21 ± 0.03 | 45.1 ± 3.1 | 0.49 ± 0.03 |
| **100 mM** | **[9.21 g/L]** | 0.031 ± 7 x 10<sup>-4</sup> | 2.83 ± 0.17 | 27.7 ± 1.7 | 0.30 ± 0.02 |
| **CG** |  |  |  |  |  |
| **10 mM** | **[0.92 g/L]** | 0.029 ± 1.6 x 10<sup>-3</sup> | 0.43 ± 0.02 | 38.6 ± 2.5 | 0.41 ± 0.03 |
| **50 mM** | **[4.60 g/L]** | 0.029 ± 1.2 x 10<sup>-3</sup> | 1.8 ± 0.23 | 38.2 ± 5.2 | 0.41 ± 0.06 |
| **100 mM** | **[9.21 g/L]** | 0.025 ± 7 x 10<sup>-4</sup> | 2.54 ± 0.02 | 25.4 ± 3.3 | 0.28 ± 0.04 |

**Figure 2.**
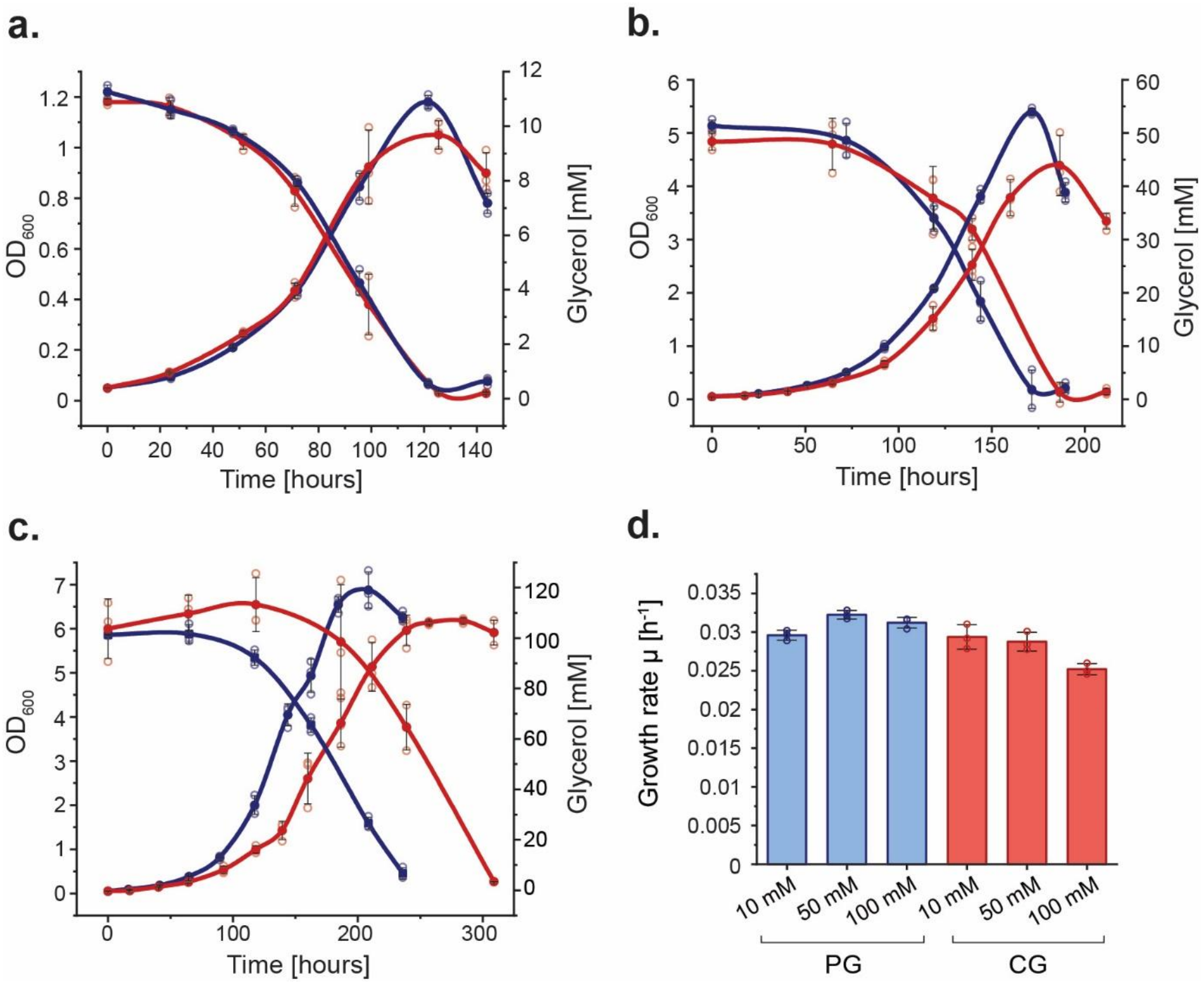
Growth and glycerol consumption of *S. acidocaldarius* MW00G at increasing concentrations of pure and crude glycerol. Growth of *S. acidocaldarius* MW00G on (**a**) 10 mM, (**b**) 50 mM, and (**c**) 100 mM glycerol supplied as pure glycerol (PG, blue circles) or crude glycerol (CG, red circles), together with the corresponding glycerol consumption over time. Cells were grown in shake flasks in Brock’s basal medium containing PG or CG as the sole carbon and energy source. Growth was monitored by measuring the culture’s optical density at 600 nm (*OD_600_*). Glycerol concentrations in the culture supernatant were determined enzymatically. (**d**) Maximum specific growth rates (*µ_max_*) on PG and CG at the indicated glycerol concentrations. Data are presented as mean ± SD of three biological replicates (n = 3), with individual data points shown as hollow dots.

### Medium composition limits growth during repetitive-batch cultivation

To evaluate CG utilization under controlled cultivation conditions, *S. acidocaldarius* MW00G was cultivated in a 1-L stirred-tank bioreactor using 50 mM CG as the sole carbon and energy source. During repetitive-batch cultivation with standard Brock medium (1x Brock), biomass formation and the CO₂ evolution rate (*CER*) progressively decreased over four consecutive batches (Figure 3a). End-of-batch biomass decreased by 11.5%, 9.58%, and 9.27% from batches 1 to 2, 2 to 3, and 3 to 4, respectively, while the corresponding decreases in *CER* were 7.31%, 13.8% and 14.5%. Glycerol remained in the culture supernatant when *CER* had already declined, indicating that termination of growth was not caused by depletion of the carbon source (Figure 3b).

**Figure 3.**
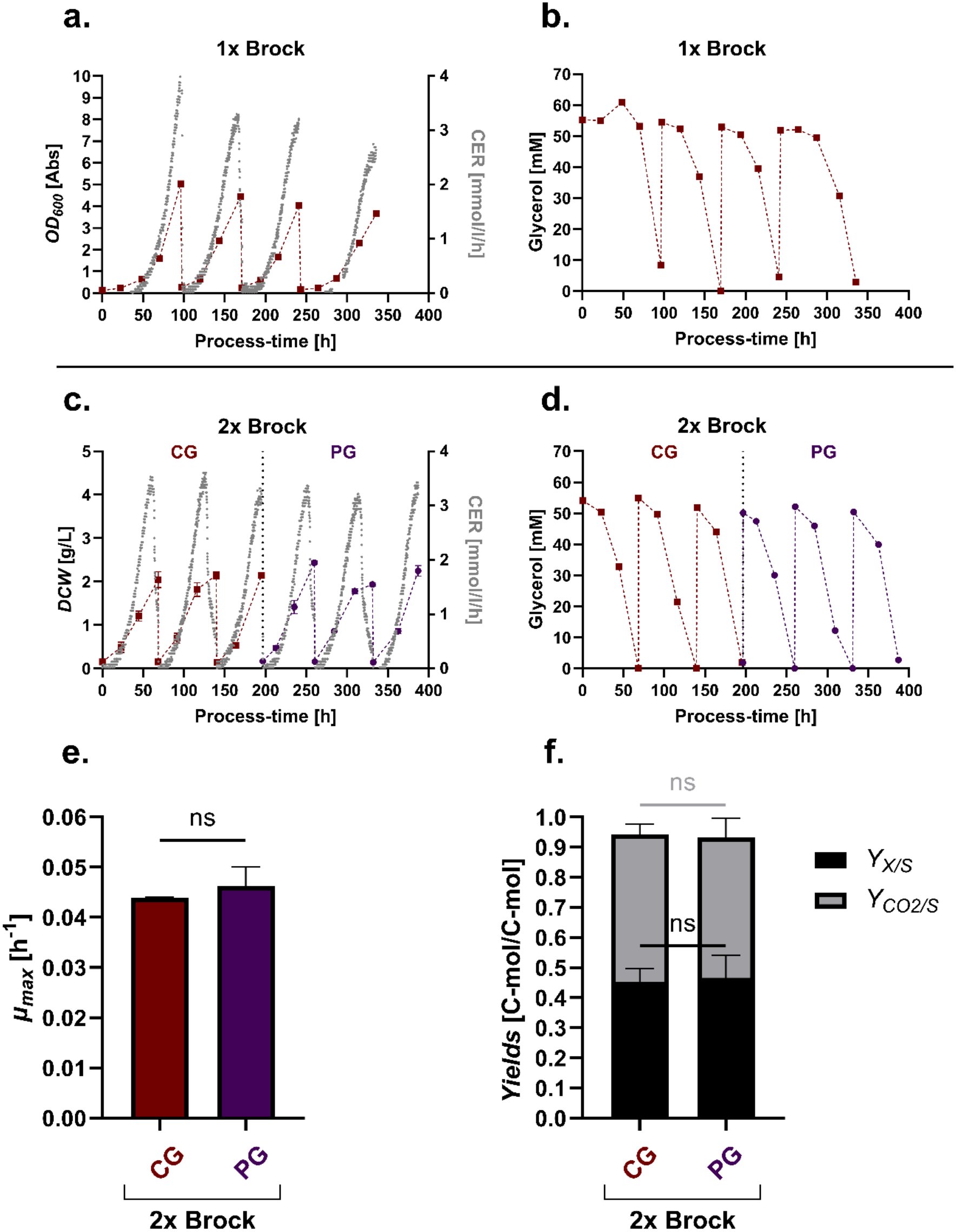
Repetitive-batch cultivation of *S. acidocaldarius* MW00G in a 1-L bioreactor. (**a**, **b**) Cultivation in standard Brock medium (1× Brock) with 50 mM crude glycerol (CG) as the sole carbon and energy source. (**a**) *OD_600_* and CO₂ evolution rate (*CER*) during four consecutive batches and (**b**) corresponding glycerol concentrations. (**c–f**) Cultivation in double-strength Brock medium (2× Brock), comprising three consecutive batches with 50 mM CG followed by three consecutive batches with 50 mM pure glycerol (PG). (**c**) Dry cell weight (*DCW*), *CER* and (**d**) corresponding glycerol concentrations. (**e**) Maximum specific growth rates (*µ_max_*) and (**f**) biomass (*Y_X/S_*) and CO₂ (*Y_CO₂/S_*) yields for the three consecutive CG and PG batches. *OD_600_* and *DCW* measurements are presented as mean ± SD of three technical replicates. Bars in (**e**) and (**f**) represent mean ± SD of the three consecutive batches for each carbon source.

We therefore investigated whether the availability of one or more medium components limited repetitive-batch cultivation. Increasing the concentrations of the Brock medium components twofold (2x Brock) prevented the progressive decline in biomass formation and *CER* over six consecutive batches, and glycerol was completely consumed (Figure 3c, d). The repetitive-batch cultivation comprised three consecutive batches with 50 mM CG followed by three consecutive batches with 50 mM PG. Biomass formation, growth rates, and biomass yields were similar during the CG and PG phases of cultivation. The three CG batches reached a mean maximum *DCW* of 2.11 ± 0.06 g L⁻¹ and a mean *µ_max_* of 0.044 ± 2 x 10^-4^ h⁻¹, compared to 2.20 ± 0.25 g L⁻¹ and 0.046 ± 3.8 x 10^-3^ h⁻¹, respectively, for the three subsequent PG batches. Mean biomass yields were likewise similar, reaching 0.39 ± 0.04 g *DCW* g⁻¹ glycerol during the CG batches and 0.40 ± 0.06 g *DCW* g⁻¹ glycerol during the PG batches (Table 2; Figure 3e, f).

**Table 2.** Growth parameters of *S. acidocaldarius* MW00G during repetitive-batch cultivation in a 1-L bioreactor with 50 mM crude glycerol (CG) or pure glycerol (PG) as the sole carbon and energy source in double-strength (2×) Brock medium. Values represent mean ± SD of three consecutive batches for each carbon source within a single repetitive-batch cultivation.

| **Carbon source** |  | ***µ<sub>max</sub>***<br>**[h<sup>-1</sup>]** | **Dry cell weight (*DCW*)**<br>**[g L<sup>-1</sup>]** | **Molar growth yield**<br>**[g *DCW* mol<sup>-1</sup>]** | **Growth yield**<br>**[g *DCW* g<sup>-1</sup>]** |
|---|---|---|---|---|---|
| **PG** |  |  |  |  |  |
| **50 mM** | **[4.60 g/L]** | 0.046 ± 4 × 10<sup>-3</sup> | 2.20 ± 0.25 | 36.92 ± 5.86 | 0.40 ± 0.06 |
| **CG** |  |  |  |  |  |
| **50 mM** | **[4.60 g/L]** | 0.044 ± 2 × 10<sup>-4</sup> | 2.11 ± 0.06 | 35.93 ± 3.43 | 0.39 ± 0.04 |

Compared to shake-flask cultivation at 50 mM glycerol, the mean maximum biomass obtained during the CG batches in 2x Brock medium was higher (2.11 ± 0.06 versus 1.80 ± 0.23 g L⁻¹), whereas the corresponding values for PG were similar (2.20 ± 0.25 versus 2.21 ± 0.03 g L⁻¹). Moreover, the mean *µ_max_* during the CG batches increased from 0.029 ± 1.2 x 10^-3^ h⁻¹ in shake flasks and 0.035 ± 2.7 x 10^-3^ h⁻¹ in the bioreactor with 1x Brock medium to 0.044 ± 2 x 10^-4^ h⁻¹ with 2x Brock medium. Together, these results indicate that the availability of one or more medium components, rather than glycerol availability, limited growth under the applied bioreactor conditions and that increasing medium-component availability stabilized repetitive-batch cultivation.

### Zinc availability contributes to the medium limitation during glycerol cultivation

To identify medium components contributing to the observed limitation, the elemental composition of the culture supernatant was analyzed during the final repetitive batch in 1x Brock medium. Zinc (Zn) concentrations decreased markedly during cultivation and fell below the quantification limit before the end of the batch (Figure 4a), suggesting that Zn availability could contribute to the observed limitation.

**Figure 4.**
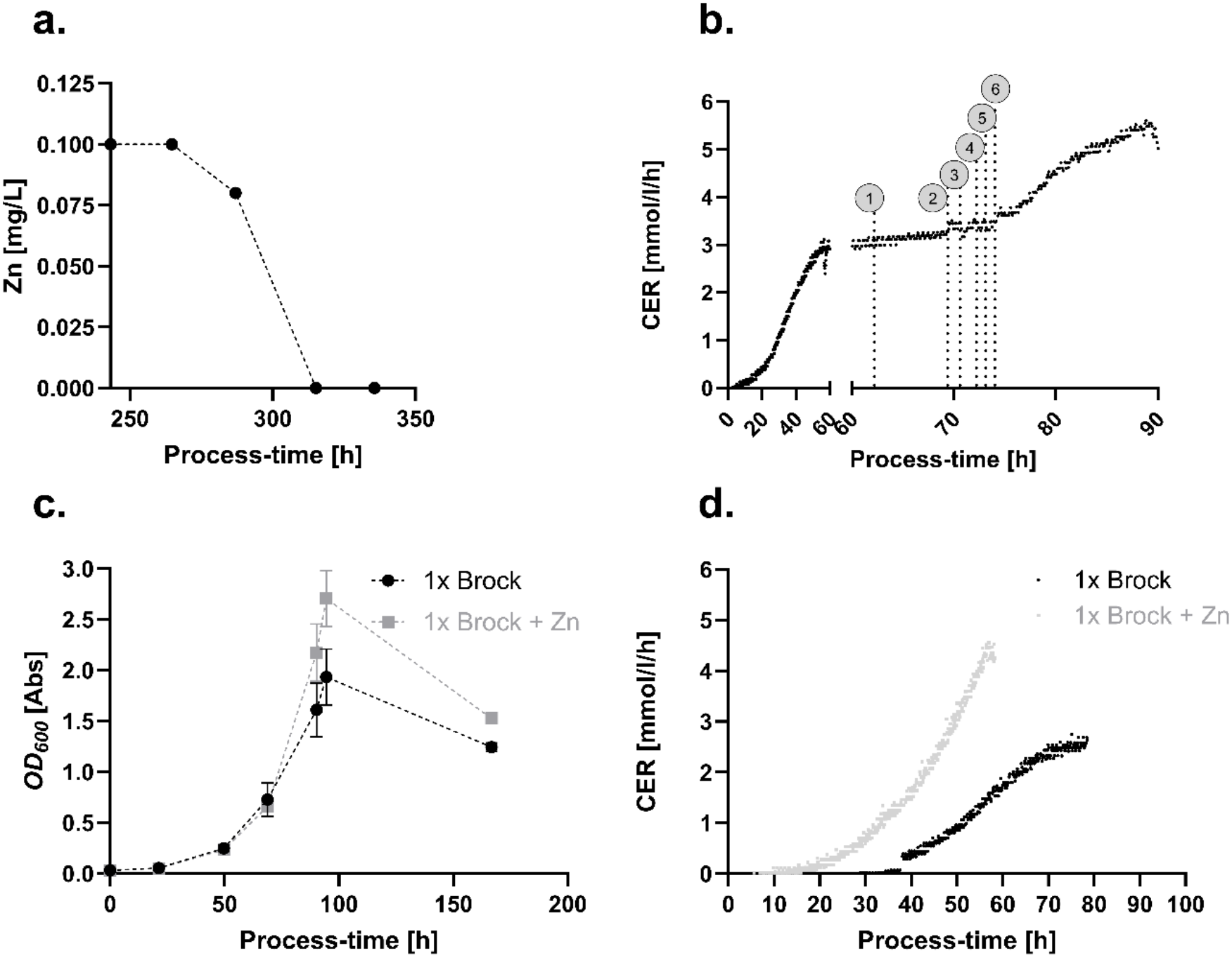
Effect of increased Zn availability on glycerol-supported growth of *S. acidocaldarius* MW00G. (**a**) Zn concentration in the culture supernatant during the final repetitive batch with 50 mM CG in standard Brock medium (1× Brock; corresponding to the final batch shown in Figure 3a, b). (**b**) CO₂ evolution rate (*CER*) during cultivation with 100 mM pure glycerol (PG) and sequential supplementation of individual medium components after stagnation of the *CER*: (1) (NH₄)₂SO₄, (2) FeCl₃·6H₂O, (3) KH₂PO₄, (4) MgSO₄·7H₂O, (5) CaCl₂·2H₂O and (6) ZnSO₄·7H₂O. (**c**) Growth of *S. acidocaldarius* MW00G in shake flasks containing standard 1× Brock medium or 1× Brock medium supplemented with threefold ZnSO₄·7H₂O. (**d**) *CER* during bioreactor cultivation in standard 1× Brock medium with 50 mM CG (fourth consecutive batch on 1x Brock) or in 1×Brock medium supplemented with threefold ZnSO₄·7H₂O and 50 mM PG (single batch performed after the spiking experiment shown in (b)). Shake-flask cultivations in (c) comprised two biological replicates, each with three technical replicates. Bioreactor cultivations in (d) were performed as one biological replicate.

This hypothesis was further investigated during cultivation on 100 mM PG, a condition selected to induce a pronounced medium limitation. When *CER* stagnated after approximately 60 h, six medium components were added sequentially: (NH₄)₂SO₄, FeCl₃·6H₂O, KH₂PO₄, MgSO₄·7H₂O, CaCl₂·2H₂O and ZnSO₄·7H₂O. Following addition of ZnSO₄·7H₂O, *CER* increased again, whereas supplementation with the components did not restore respiratory activity (Figure 4b). These observations pointed to Zn availability as a candidate contributor to the medium limitation.

The effect of increased Zn availability was subsequently tested independently in shake-flask cultures. Increasing the ZnSO₄·7H₂O concentration threefold in otherwise standard 1x Brock medium increased the maximum *OD_600_* by 39.9% compared to the 1x Brock reference (Figure 4c).

Finally, Zn supplementation was evaluated under controlled bioreactor conditions. The Zn-supplemented batch (1x Brock with threefold ZnSO₄·7H₂O, 50 mM PG) was run after the previously described consecutive 2x Brock batch series and the spiking experiments (Figure 4b), and was compared to the fourth consecutive batch on 1x Brock medium (50 mM CG). Increasing the Zn concentration, increased the maximum *CER* by 65.8%, from 2.75 to 4.55 mmol L⁻¹ h⁻¹, and *µ_max_* by 43.8%, from 0.034 to 0.048 h⁻¹ (Figure 4d). The resulting *µ_max_* was comparable to that obtained in 2x Brock medium (0.046 h⁻¹), while batch duration was reduced by 37.1%. Together, these observations highlight the importance of Zn availability for glycerol-supported growth of *S. acidocaldarius* MW00G, particularly at high cell densities.

### A glycerol-responsive expression system couples recombinant protein production to CG utilization

Having established CG as a suitable substrate for growth and biomass formation, we next asked whether glycerol utilization could be directly coupled to recombinant protein production. In our previous analysis of glycerol metabolism in *S. acidocaldarius*, the glycerol kinase gene *saci_2033* showed strongly increased expression during growth on glycerol (Schmerling et al. 2025). We therefore used the promoter region of *saci_2033* (*P_glyc_*) to establish a glycerol-responsive expression system in which the process substrate itself provides the nutritional signal for recombinant protein expression, avoiding the need for addition of a separate inducer. The thermostable β-galactosidase LacS from *Saccharolobus solfataricus* was used as a reporter protein.

To evaluate the performance of the newly established *P_glyc_* expression system, it was compared with three previously established promoters for protein expression: the pentose-inducible *P_ara_* promoter (van der Kolk et al. 2020), the strong constitutive *P_gdhA_* and *P_sac7d_* promoters (Berkner et al. 2010), and the stress-responsive *P_hsp20_* promoter, which was selected as a potentially strong inducible promoter (Bhowmick et al. 2023). Importantly, the *P_ara_* promoter responds to L-arabinose and D-xylose, both of which can be metabolized by *S. acidocaldarius*, as well as to D-arabinose, which is not metabolized and can therefore serve as an artificial inducer (van der Kolk et al. 2020).

Promoter characterization was performed with 10 mM CG or PG (Figure 5, Supplementary Figure 2). For comparison, expression was additionally analyzed during growth in N-Z-amine/D-xylose medium, a medium composition known to support robust growth and *P_ara_* promoter induction (Supplementary Figure 3) (Kuschmierz et al. 2024). Cultures were harvested at an *OD_600_* of approximately 0.6, and samples were normalized to the same *OD_600_* prior to crude-extract preparation. LacS production was quantified as specific LacS activity in crude cell extracts using pNPG at 70 °C. The LacS content in total cellular protein was estimated from the specific activity of the crude extract relative to that of purified LacS (Supplementary Table 3).

**Figure 5.**
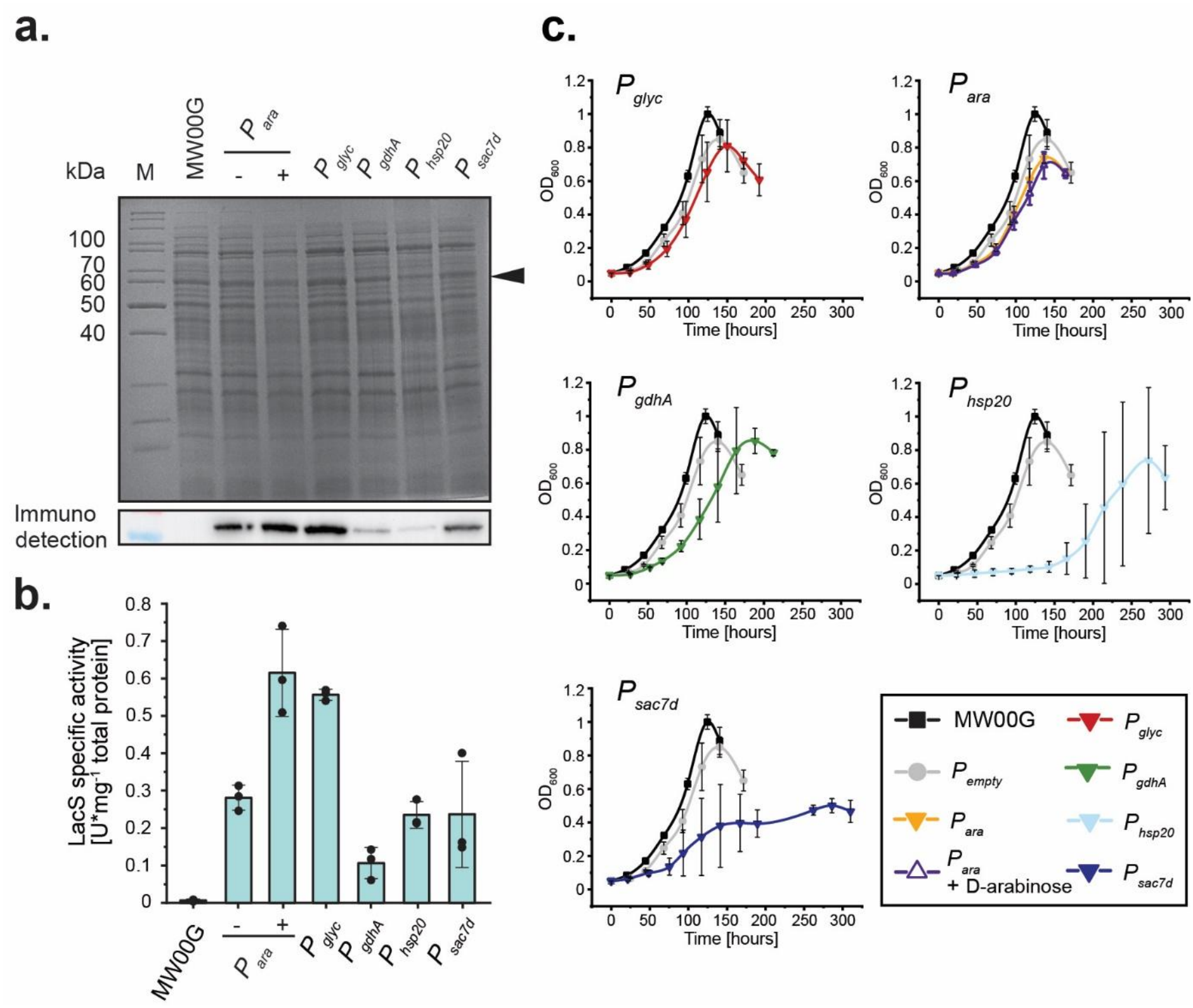
Effect of different promoters on LacS production and growth of *S. acidocaldarius* MW00G on crude glycerol. All strains were grown in Brock’s basal medium containing 10 mM crude glycerol (CG) as the sole carbon and energy source. Cultures carrying the *Para* expression construct were either grown without inducer (-) or induced with 0.05% (w/v) D-arabinose during logarithmic growth at *OD_600_* ≈ 0.3–0.4 (*Para* (+) D-arabinose). **(a)** Coomassie-stained SDS-PAGE and immunoblot analysis of cell lysates from *S. acidocaldarius* MW00G expressing C-terminally Twin-Strep-tagged LacS under the control of the indicated promoters. The arrow indicates LacS at the expected molecular mass of approximately 60 kDa. The parental strain MW00G without plasmid served as a negative control. Cell samples were adjusted to *OD_600_* = 10, and 15 µL of cell lysate was loaded per lane. **(b)** β-Galactosidase activity in crude extracts determined at 70 °C using pNPG as substrate and monitoring pNP formation at 410 nm. Specific activities are expressed as U mg⁻¹ total protein. **(c)** Growth of the parental strain MW00G and strains carrying either the promoterless control plasmid (*Pempty*) or *lacS* expression constructs under the control of the indicated promoters. Symbols and colors are defined in the figure. The SDS-PAGE and immunoblot in (a) are representative of three biological replicates. Data in (b) and (c) represent three biological replicates (*n* = 3). Error bars indicate SD; individual data points are shown in (b).

*P_glyc_* supported efficient recombinant protein production during growth on CG, reaching a specific LacS activity of 0.55 ± 0.02 U mg⁻¹ total protein, corresponding to an estimated LacS content of 0.84 ± 0.02% of total cellular protein. On PG, the specific LacS activity was lower, reaching 0.35 ± 0.15 U mg⁻¹, corresponding to an estimated LacS content of 0.52 ± 0.02%. *P_glyc_* cultures also grew more slowly on PG than on CG (*µ_max_* = 0.013 ± 1 x 10^-3^ versus 0.021 ± 2 x 10^-3^ h⁻¹), although similar maximum cell densities were reached under both conditions.

Thus, *P_glyc_* supported recombinant LacS production during growth on CG without the need for an additional inducer.

The inducible promoter *P_ara_* provided an expression strategy complementary to *P_glyc_*, allowing independent control over recombinant protein production through induction at a defined stage of cultivation. Initial experiments showed that addition of D-arabinose (0.05 % (w/v)) at the beginning of cultivation strongly impaired growth (Supplementary Fig. 2). D-arabinose was therefore added during logarithmic growth at an *OD_600_* of 0.3–0.4 in all subsequent experiments. Without inducing the *P_ara_*-regulated expression, specific LacS activities were 0.28 ± 0.03 and 0.17 ± 0.02 U mg⁻¹ total protein on CG and PG, respectively. D-Arabinose induction increased the specific LacS activity approximately twofold on CG to 0.62 ± 0.12 U mg⁻¹ and almost fivefold on PG to 0.83 ± 0.04 U mg⁻¹, corresponding to estimated LacS contents of 0.92 ± 0.18% and 1.25 ± 0.06% of total cellular protein, respectively. When D-arabinose was added during logarithmic growth, the resulting *µ_max_* values were similar to those of the corresponding uninduced *P_ara_* cultures. On CG, induced *P_ara_* and *P_glyc_* therefore supported comparable levels of LacS production, with *P_glyc_* requiring no additional inducer.

The remaining expression systems showed lower reporter activity or less favorable growth characteristics under glycerol growth conditions. *P_gdhA_* displayed comparatively low specific LacS activities of 0.11 ± 0.04 U mg⁻¹ on CG and 0.09 ± 0.02 U mg⁻¹ on PG. *P_hsp20_* showed an approximately twofold higher specific LacS activity on PG than on CG (0.48 ± 0.08 versus 0.24 ± 0.04 U mg⁻¹), accompanied by slower and more variable growth on CG. *P_sac7d_* showed the strongest growth impairment during cultivation on CG, with a *µ_max_* of 0.012 ± 2 x 10^-3^ h⁻¹ and a maximum *OD_600_* of 0.57 ± 0.09, compared with a µₘₐₓ of 0.016 ± 3 x 10^-4^ h⁻¹ and a maximum *OD_600_* of 0.89 ± 0.1 on PG. In contrast to these differences in growth, *P_sac7d_*-driven specific LacS activities were nearly identical on CG and PG (0.24 ± 0.14 and 0.25 ± 0.11 U mg⁻¹, respectively). Thus, the effects of the different promoters on growth did not directly correlate with the levels of recombinant LacS production.

A pronounced dependence on the growth condition became evident when promoter activities were compared with those obtained in N-Z-amine/D-xylose medium (Supplementary Table 3, Supplementary Figure 3). All five promoters showed substantially higher specific LacS activities under these conditions than during growth on CG or PG. The highest reporter activity was obtained with induced *P_ara_*, reaching 3.08 ± 0.18 U mg⁻¹ and corresponding to an estimated LacS content of 4.62 ± 0.27% of total cellular protein. *P_sac7d_* and *P_hsp20_* yielded estimated LacS contents of 3.42 ± 1.26% and 3.13 ± 0.37%, respectively, while *P_glyc_* and *P_gdhA_* yielded 2.23 ± 0.20% and 1.99 ± 0.59%, respectively. Notably, *P_gdhA_* and *P_sac7d_*, despite their previous classification as strong constitutive promoters, displayed pronounced differences in reporter activity between growth conditions. Thus, constitutive expression from these promoters does not imply condition-independent promoter strength.

Taken together, the comparative promoter analysis across different growth media identified *P_glyc_* as a glycerol-responsive promoter that couples recombinant protein production to the process substrate and performs particularly well during growth on CG. *P_ara_* provides a complementary inducible system, achieving reporter production on CG comparable to that of *P_glyc_*, but requires the addition of a separate inducer at an appropriate stage of cultivation. At the same time, the behavior of *P_gdhA_*, *P_hsp20_*, and *P_sac7d_* demonstrates that promoter activity and the effects of recombinant expression on growth are strongly influenced by the growth conditions.

Because LacS activity was determined from cultures harvested at a standardized *OD_600_* of approximately 0.6, these measurements compare LacS production relative to total cellular protein at a defined stage of growth rather than total recombinant protein production per culture volume. Moreover, the promoter screening was performed at 10 mM glycerol and therefore did not exploit the substantially higher biomass concentrations attainable at increased glycerol concentrations. Consequently, the present comparison assesses promoter performance and its effects on growth under the respective conditions but does not directly determine which promoter–medium combination provides the highest volumetric protein titer or productivity.

### *P_glyc_* and *P_ara_* support production of trehalose glycosyltransferring synthase on crude glycerol

To determine whether the CG-based expression platform could support production of an archaeal enzyme beyond the LacS reporter, we selected the thermostable trehalose glycosyltransferring synthase (TreT, *ttx_0217*) from *Thermoproteus tenax*. TreTs are promising biocatalysts for the synthesis of trehalose and trehalose analogues, catalyzing the formation of α,α-1,1-glycosidic linkages from nucleotide-activated glucose donors. For heterologous expression in *S. acidocaldarius* MW00G, the native *T. tenax orfY-treT* gene arrangement was used, with TreT carrying a C-terminal Twin-Strep tag.

During growth on 10 mM CG, expression under the control of *P_glyc_* resulted in a TreT activity of 0.21 ± 0.04 U mg⁻¹ total protein (Figure 6). In comparison, basal expression from *P_ara_* yielded 0.04 ± 8 x 10^-3^ U mg⁻¹, whereas induction with 0.05% (w/v) D-arabinose during logarithmic growth increased TreT activity to 0.34 ± 0.17 U mg⁻¹. Thus, both *P_glyc_* and induced *P_ara_* supported production of active TreT during growth on CG, extending the CG-based expression platform beyond the LacS reporter to another heterologous archaeal enzyme.

**Figure 6.**
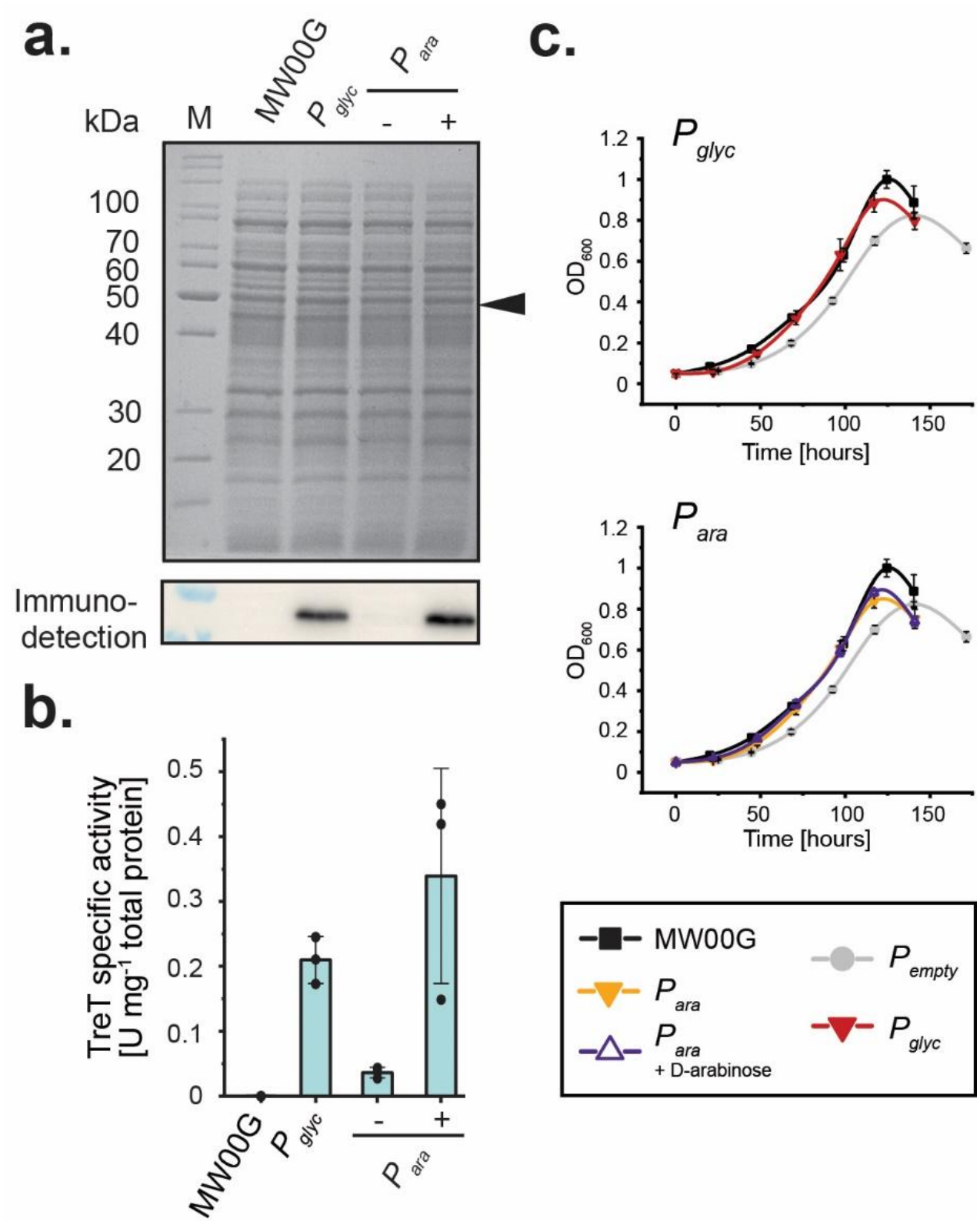
Production of active TreT in *S. acidocaldarius* MW00G during growth on crude glycerol. *S. acidocaldarius* MW00G strains carrying the *Thermoproteus tenax orfY-treT* expression construct under the control of *P_glyc_* or *P_ara_* were grown in Brock basal salt medium containing 10 mM crude glycerol (CG) as the sole carbon and energy source. TreT carried a C-terminal Twin-Strep tag. *P_ara_*-controlled expression was analyzed without induction (−) and following induction with 0.05% (w/v) D-arabinose (+) during logarithmic growth (*OD₆₀₀* ≈ 0.3–0.4). **(a)** Coomassie-stained SDS-PAGE and immunoblot analysis of cell lysates. The arrow indicates C-terminally Twin-Strep-tagged TreT at the expected molecular mass. The parental strain MW00G served as negative control. **(b)** TreT activity in soluble cell extracts determined at 70 °C for *P_glyc_* and *P_ara_* without (−) or with (+) induction. Specific activities are expressed as U mg⁻¹ total protein. **(c)** Growth of the parental strain MW00G, the promoterless control strain (*P_empty_*), and strains carrying the *orfY-treT* construct under the control of *P_glyc_* or *P_ara_*. Cultures carrying the *P_ara_*-controlled expression system were grown without or with D-arabinose induction as described above. The SDS-PAGE and immunoblot in (a) are representative of three biological replicates. Data in (b) and (c) represent three biological replicates (*n* = 3). Error bars indicate SD; individual data points are shown in (b).

## DISCUSSION

The present study demonstrates that the acidic glycerol-rich fraction remaining after biodiesel downstream processing can be used as a feedstock for the thermoacidophilic archaeon *S. acidocaldarius* with only limited additional pretreatment. The feedstock investigated here had already undergone MeOH recovery and acidification, leaving an acidic glycerol-rich stream from which only the remaining hydrophobic fraction had to be removed before cultivation. No further purification or pH adjustment was required. This compatibility between feedstock properties and the cultivation requirements of *S. acidocaldarius* illustrates a potential advantage of matching industrial side streams with extremophile physiology rather than extensively modifying the feedstock to accommodate a conventional production host.

A notable feature of glycerol-supported growth of *S. acidocaldarius* MW00G is the high biomass formation achieved in minimal medium without amino acid supplementation. In our previous work (Schmerling et al. 2025), glycerol supported substantially higher biomass concentrations than those reported for other carbon sources (Joshua Chijioke et al. 2011; Wagner et al. 2014; Wagner et al. 2018; Wang et al. 2019). Similarly, *S. acidocaldarius* MW00G efficiently utilized CG across the tested concentration range after only limited feedstock conditioning. Growth on CG and PG was similar at 10 mM glycerol, whereas increasing CG concentrations progressively delayed growth and glycerol consumption. Nevertheless, glycerol was almost completely consumed even at 100 mM CG, and high biomass concentrations of up to *OD_600_* 7 were reached. While the maximum specific growth rate remained largely unchanged across the tested PG concentrations, it decreased at higher CG concentrations, suggesting that residual constituents of the crude feedstock may affect growth kinetics. However, this concentration-dependent effect cannot be attributed to a specific CG component based on the present data. In contrast, the pronounced decrease in biomass yield at 100 mM glycerol observed for both PG and CG suggested that limitations in medium composition, particularly trace element availability, may restrict biomass formation at elevated glycerol concentrations.

This was further confirmed by controlled bioreactor cultivation, which identified medium composition as an important determinant of glycerol-supported growth. Increasing the concentrations of all Brock medium salts to twice their standard levels (for details, see the section “Bioreactor cultivation and repetitive-batch operation”), while maintaining the glycerol concentration at 50 mM, stabilized repetitive-batch cultivation. Subsequently, Zn availability was identified as an important contributor to the observed medium limitation. Increased Zn availability improved biomass formation in shake flasks and increased *CER* and *µ_max_* under controlled bioreactor conditions. As Zn is an essential micronutrient with structural and catalytic functions in numerous cellular proteins, the high biomass concentrations reached during glycerol cultivation may increase the total cellular Zn requirement, causing the standard Zn concentration in Brock medium to become limiting. The present data do not establish the cellular mechanism underlying the Zn response or demonstrate a specific requirement for Zn in glycerol catabolism. Nevertheless, these results identify Zn availability as a relevant parameter for further medium and process optimization.

A particularly attractive consequence of the high biomass formation on glycerol is the potential for recovering valuable archaeal lipids. Membrane-spanning tetraether lipids (TELs) represent a distinctive archaeal product class whose ether-linked isoprenoid chains and membrane-spanning architecture confer exceptional physicochemical stability. These properties have stimulated the development of TEL-containing liposomes and archaeosomes as robust delivery systems, including applications in oral drug delivery, where stability under acidic and gastrointestinal conditions is particularly advantageous (Viktor Sedlmayr 2023; Vidakovic et al. 2024; Sedlmayr et al. 2025). More recently, *S. acidocaldarius*-derived ether lipids have also been investigated as components of lipid nanoparticles for nucleic-acid delivery (Sedlmayr et al. 2024). The high biomass concentrations achieved on glycerol therefore provide an attractive starting point for exploring CG as a feedstock for archaeal lipid production. However, TEL composition under these cultivation conditions remain to be investigated. Notably, continuous cultivation of *S. acidocaldarius* has already been established for biomass and archaeal lipid production (Rastädter et al. 2023; Rausch et al. 2026).

Beyond TELs, *S. acidocaldarius* offers opportunities for producing additional valuable biomolecules, including, for example, compatible solutes and other extremolytes and extremozymes (Quehenberger et al. 2017). Combining the production of these compounds with the recovery of archaeal lipids could ultimately enable integrated biomass valorization, increasing the range of products obtained from an industrial side stream.

Recombinant protein production provides a complementary route for such valorization. The elevated cultivation temperature of *S. acidocaldarius* may favor correct folding and oligomeric assembly of proteins from (hyper)thermophilic organisms that are difficult to obtain in functional form in conventional mesophilic hosts. For proteins from (hyper)thermophilic Archaea, the archaeal cellular environment may offer additional advantages, particularly where specific cofactor or metal-center incorporation, post-translational modifications, or interactions with other archaeal cellular components are required (Straub et al. 2018; Scott, Williams, and Santangelo 2021; Kuschmierz et al. 2024). The glycerol-responsive *P_glyc_* expression system established here is attractive in this context because it directly couples recombinant protein production to utilization of the process substrate without the need for a separate inducer, whereas *P_ara_* allows external control of gene expression independently of glycerol utilization. The promoter comparison also demonstrated that expression systems need to be evaluated under the growth conditions intended for production. In particular, *P_gdhA_* and *P_sac7d_* showed pronounced differences in reporter production between glycerol and N-Z-amine/D-xylose medium despite their previous description as strong constitutive promoters (Berkner et al. 2010). Constitutive expression therefore does not imply condition-independent promoter strength. At the same time, the higher specific LacS production observed in complex medium cannot be translated directly into higher process-level productivity because expression was quantified relative to total cellular protein at a standardized biomass concentration and the promoter screening used cultures grown with only 10 mM glycerol in the medium. Future optimization should therefore evaluate recombinant protein production at increased glycerol concentrations in shake-flask cultures for routine laboratory applications and under high-cell-density cultivation conditions in controlled bioreactors for larger-scale production, with particular emphasis on volumetric protein titer and productivity.

TreT from *Thermoproteus tenax* illustrates the potential of recombinant protein production within the broader valorization concept. The production of active TreT under the control of *P_glyc_* and *P_ara_* extended the concept established with the LacS reporter to a biotechnologically relevant heterologous archaeal enzyme. TreT is itself an attractive thermostable biocatalyst for the synthesis of trehalose and modified trehalose analogues (Kouril et al. 2008; Urbanek et al. 2014; Parker et al. 2020), including functionalized derivatives that have been developed as probes for mycobacterial research and detection using bioorthogonal labeling approaches (O’Neill et al. 2017; Kalera et al. 2024). Beyond its potential as a thermostable biocatalyst for the synthesis of higher-value carbohydrate products, TreT is also of interest in the context of metabolic engineering.

## CONCLUDING REMARKS

Taken together, the technological potential of *S. acidocaldarius* lies not in direct competition with established bacterial and yeast cell factories but in applications where its thermoacidophilic physiology and archaeal cellular context provide specific advantages. Cultivation at high temperature and low pH can reduce contamination pressure and facilitate antibiotic-free cultivation, while elevated temperatures may improve substrate solubility and facilitate removal of volatile compounds. In the present study, these cultivation characteristics coincide with an acidic industrial feedstock, high biomass formation and access to product classes that are characteristic of Archaea or may benefit from an archaeal production environment. Further process development should therefore combine the optimization of feedstock utilization and cultivation conditions with product-oriented metabolic engineering of *S. acidocaldarius*. The broader opportunity lies in matching feedstock properties, extremophile physiology, and process conditions with the generation of distinctive products to create bioprocesses that exploit the unique biology of Archaea.

## MATERIALS AND METHODS

### Chemicals

Chemicals used for the cultivation of *Escherichia coli* and *Sulfolobus acidocaldarius*, including lysogeny broth (LB), N-Z-amine, sucrose, glycerol, Tris and salts, were obtained from Carl Roth (Karlsruhe, Germany), unless stated otherwise. Crude glycerol samples were supplied by KFS Biodiesel (Cloppenburg, Germany).

### Pretreatment of crude glycerol

CG was subjected to two consecutive phase-separation steps to remove the residual hydrophobic fraction. For each separation step, CG was transferred to a separatory funnel and incubated overnight until the hydrophobic and glycerol-rich phases were visibly separated. The glycerol-rich phase was collected without disturbing the hydrophobic phase and subjected to a second phase-separation step. The resulting glycerol-rich fraction was used for cultivation experiments, while the hydrophobic fraction was discarded. No further purification or pH adjustment was performed before addition of CG to the cultivation medium.

### Shake-flask cultivation of *S. acidocaldarius*

*S. acidocaldarius* MW00G (Schmerling et al. 2025), a glycerol-adapted derivative of the uracil-auxotrophic strain MW001, was cultivated at 76 °C and 120 rpm in Brock basal salt medium pH 3 supplemented with 100 µg mL⁻¹ uracil and the indicated carbon and energy source. For glycerol growth experiments, cells were cultivated in 100 mL medium in 1 L Erlenmeyer flasks with 10–100 mM pure glycerol (PG) or pretreated CG as the sole carbon and energy source. Precultures were grown on PG to an *OD_600_* of approximately 0.6 and used to inoculate experimental cultures to an initial *OD_600_* of 0.05. Growth was monitored by measuring the *OD_600_* over time.

### Determination of glycerol concentrations in shake-flask cultures

For determination of glycerol consumption during shake-flask cultivation, 0.5-mL culture samples were collected at the indicated time points when also the *OD_600_* was determined and cells were removed by centrifugation for 5 min at 13.000 xg. Glycerol concentrations in the supernatants were determined enzymatically using recombinant glycerol kinase Saci_2033 in a coupled assay with pyruvate kinase (PK) and lactate dehydrogenase (LDH; both from rabbit muscle; Merck, Darmstadt, Germany), as described previously (Schmerling et al. 2025).

The reaction mixture contained 0.1 M MOPS-KOH (pH 6.5), 0.7 mM NADH, 1 mM phosphoenolpyruvate (PEP), 5 mM ATP, 5 mM MgCl₂, 5.5 U LDH, 2.8 U PK and 0.4 U Saci_2033. Reactions were initiated by addition of 20 µL appropriately diluted sample containing a maximum glycerol concentration of 0.5 mM to a final reaction volume of 200 µL. NADH consumption was monitored at 42 °C using an Infinite M200 plate reader (Tecan Group AG, Männedorf, Switzerland). Glycerol concentrations were quantified using an NADH calibration curve ranging from 0 to 0.7 mM. Measurements were performed in technical triplicates.

### Zn-supplementation shake-flask experiments

To assess the effect of increased Zn availability, shake-flask cultivations were performed in sterilized 100-mL long-neck Erlenmeyer flasks (Carl Roth, ROTILABO®, Karlsruhe, Germany) containing standard 1× Brock medium or 1× Brock medium in which ZnSO₄·7H₂O was increased to threefold the standard concentration (2.30 µM vs. 0.765 µM ZnSO_4_·7 H_2_O). Both media contained 50 mM PG as the sole carbon and energy source. Cultures were inoculated to an initial *OD_600_* of 0.025 and incubated at 75 °C in a temperature-controlled oil-bath shaker (WTB35, Memmert, Schwabach, Germany). Samples were collected daily and *OD_600_* was determined using an ONDA V-10 Plus spectrophotometer (Giorgio Bormac, Carpi, Italy).

### Bioreactor cultivation and repetitive-batch operation

*S. acidocaldarius* MW00G was cultivated in a 2 L stirred-tank bioreactor (Infors HT, Bottmingen, Switzerland) with a working volume of 1 L. The system was controlled using a Labfors 5 bioreactor system (Infors HT, Bottmingen, Switzerland), and online process data were recorded using the Lucullus process information management system (Securecell, Urdorf, Switzerland). Initial cultivations were performed in standard Brock medium (1× Brock) containing 9.84 mM (NH₄)₂SO₄, 2.06 mM KH₂PO₄, 1.01 mM MgSO₄·7H₂O, 0.48 mM CaCl₂·2H₂O, 74.0 µM FeCl₃·6H₂O, 11.8 µM Na₂B₄O₇·10H₂O, 9.10 µM MnCl₂·4H₂O, 0.765 µM ZnSO₄·7H₂O, 0.293 µM CuCl₂·2H₂O, 0.124 µM Na₂MoO₄·2H₂O, 0.151 µM VOSO₄·2H₂O, and 0.036 µM CoSO₄·7H₂O, with the pH adjusted to 3.0 using 4.8% H₂SO₄. For subsequent repetitive-batch experiments, double-strength Brock basal medium (2× Brock), containing all basal salts and trace elements listed above at twice their respective concentrations, was used. PG or pretreated CG was supplied at a final glycerol concentration of 50 mM as the sole carbon and energy source.

Cultivations were performed at 75 °C with an agitation rate of 350 rpm. The pH was maintained at 3.0 by automated addition of 4.8% H₂SO₄ or 5 M NaOH. Dissolved oxygen was monitored using a VisiFerm DC Arc 225 probe (Hamilton, Bonaduz, Switzerland) and maintained above 20% by aeration at 0.5 vvm using pressurized air. The concentrations of CO₂ and O₂ in the off-gas were measured continuously using a BlueSens off-gas analyzer (BlueSens gas sensor GmbH, Herten, Germany).

For repetitive-batch cultivation, the end of each batch was defined by a decrease in the CO₂ signal together with complete glycerol consumption. At the end of each batch, 900 mL of culture broth was removed through a dip pipe, leaving 100 mL in the bioreactor as inoculum for the subsequent batch. The next batch was initiated by addition of 900 mL fresh medium containing salts, trace elements, and carbon source at concentrations calculated to restore a final working volume of 1 L and the respective starting medium composition.

### Sequential medium-component supplementation

To investigate which medium components contributed to the limitation observed during glycerol-supported cultivation, an additional bioreactor cultivation was performed in 1× Brock medium with 100 mM PG as the sole carbon and energy source. This glycerol concentration was selected to induce a pronounced medium limitation. Following stagnation of the CO₂ evolution rate (CER), six medium components were added sequentially in the following order: (NH₄)₂SO₄, FeCl₃·6H₂O, KH₂PO₄, MgSO₄·7H₂O, CaCl₂·2H₂O, and ZnSO₄·7H₂O. Each component was added at an amount corresponding to twice its concentration in standard 1× Brock medium, resulting in a threefold concentration of the respective component after supplementation. CER was monitored continuously to assess the response to each addition.

### Zn supplementation during bioreactor cultivation

The effect of increased Zn availability was subsequently evaluated during bioreactor cultivation in standard 1× Brock medium containing 50 mM PG. ZnSO₄·7H₂O was increased to 2.30 µM, while the concentrations of the remaining medium components were unchanged. Cultivation conditions and online process monitoring were as described above. The standard 1× Brock and Zn-supplemented bioreactor conditions were each evaluated in a single bioreactor cultivation.

### Bioreactor sampling and dry cell weight determination

Samples were collected daily. Before sampling, the sampling line and port were flushed by discarding 5 mL of culture broth, after which 24 mL of culture was collected. *OD_600_* was measured in technical triplicates using an ONDA V-10 Plus spectrophotometer (Giorgio Bormac, Carpi, Italy). The pH was additionally measured offline at room temperature using an inoLab pH 7110 meter (Xylem Analytics, Weilheim, Germany).

For determination of dry cell weight (*DCW*), 5 mL culture broth was transferred to pre-dried and pre-weighed glass tubes and centrifuged at 2,500 × *g* for 20 min at 4 °C (Sigma 3-18KS, Osterode am Harz, Germany). Measurements were performed in technical triplicates. Cell pellets were dried for at least 72 h at 75 °C and subsequently weighed at room temperature using an analytical balance (ME204, Mettler Toledo, Greifensee, Switzerland).

### HPLC analysis of glycerol

Glycerol concentrations in bioreactor supernatants were determined using a Vanquish HPLC system (Thermo Fisher Scientific, Waltham, MA, USA) equipped with an Aminex HPX-87H column (300 × 7.8 mm; Bio-Rad, Hercules, CA, USA) and a RefractoMax 520 refractive-index detector (ERC Inc., Saitama, Japan). Separation was performed at 30 °C using 4 mM H₂SO₄ prepared in Milli-Q water as the mobile phase at a flow rate of 0.5 mL min⁻¹. Chromatograms were processed using Chromeleon 7.3.2 MUe (Thermo Fisher Scientific), and glycerol concentrations were calculated from linear calibration curves prepared from defined standards.

### Determination of Zn concentrations by ICP-OES

Zn concentrations in culture supernatants were determined by inductively coupled plasma optical emission spectroscopy (ICP-OES) as described previously (Pekarsky et al. 2020; Kriechbaum et al. 2024). Measurements were performed using an iCAP-series ICP-OES instrument (Thermo Fisher Scientific, Waltham, MA, USA) equipped with an ASX-520 autosampler (Teledyne CETAC, Omaha, NE, USA), a concentric nebulizer and a cyclonic spray chamber. Zn concentrations were quantified by external calibration using aqueous standards. The lowest Zn concentration included in the calibration was 0.11 mg L⁻¹.

### Determination of growth and process parameters

The maximum specific growth rate (*µ_max_*) during bioreactor cultivation was determined from the CO₂ off-gas signal. The exponential growth phase was identified from the CO₂ profile, an exponential function was fitted to the steepest section of the curve, and *µ_max_* was obtained from the corresponding exponential coefficient.

The CER was calculated from the inlet gas flow rate and CO₂ concentration measured in the reactor off-gas, accounting for changes in gas composition caused by O₂ consumption, CO₂ production and water vapor. Pressurized air was used as the sole inlet gas, with O₂ and CO₂ concentrations of 20.95% and 0.04%, respectively. A molar gas volume of 22.414 L mol⁻¹ was used to convert volumetric into molar gas flow (Equations 1–3).

To account for changes in gas composition resulting from O_2_ consumption, CO_2_ production, and water vapour, an inert correction factor (*r_inert_*) was calculated in Equation (1), where *Y_O_*_2*corr*_ and *Y_CO_*_2*corr*_ are the corrected O_2_ and CO_2_ concentrations of the inlet gas, respectively, and *x_O_*_2*offgas*_ and *x_CO_*_2*offgas*_ are the measured O_2_ and CO_2_ concentrations in the off-gas.

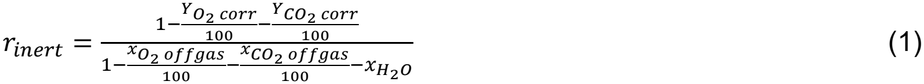

The water vapor fraction (*x_H_*_2*O*_) was determined from the difference between the O_2_ concentration of the dry inlet air and the O_2_ concentration measured after humidification at the beginning of the batch (Equation (2), where *x_O_*_2*In*_= 20.95% and *x_O_*_2*Wet*_= 18.98%) resulting in a water vapor fraction of *x_H_*_2*O*_∼0.09.

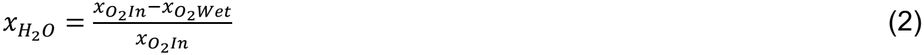

The CER was calculated according to Equation (3), with *V_Air_* being the inlet air (L min^-1^), *V_m_* being the molar gas volume, and *V_reactor_* being the reactor volume (L), calculated respecting weight of the reactor and density of the cultivation medium.

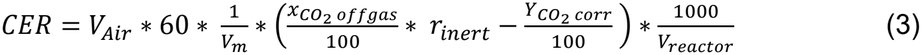

The biomass yield (*Y_X/S_*) was calculated as the ratio of biomass formed to glycerol consumed. The mass-based biomass yield [g*_DCW_* g_glycerol_^-1^] was calculated directly from the respective changes in biomass and glycerol. The molar biomass yield [g*_DCW_* mol_glycerol_^-1^] was calculated by converting the amount of consumed glycerol to moles using its molar mass (92.09 g mol^-1^). For calculation of the carbon-biomass yield [C-mol*_X_* C-mol*_S_*^-1^], biomass was converted to C-mol using the elemental composition of *S. acidocaldarius* (Julian Quehenberger 2019). The carbon-molar biomass yield was determined as the ratio of the biomass formation rate, *r_X_* [C-mmol L^-1^ h^-1^], to the substrate uptake rate, *r_S_* [C-mmol L^-1^ h^-1^]. *r_S_* was calculated according to Equation, including the molarity of glycerol [g/C-mol] (4). *S_u_* was calculated according to Equation (5) from the difference in the amount of substrate in the broth (*S*) [g] between two timepoints.

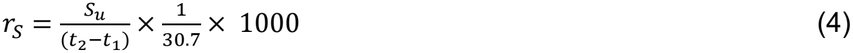

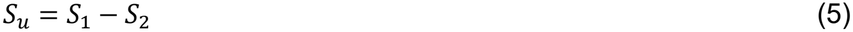

The CO_2_ yield (*Y_CO2/S_*) [C-mol_CO2_ C-mol_S_^-1^] was calculated as the ratio of the CER [C-mol_CO2_ L^-1^ h^-1^] to the substrate uptake rate *r_S_* [C-mmol L^-1^ h^-1^].

### Molecular cloning

*E. coli* strains DH5α and ER1821 were used for cloning and methylation of *S. acidocaldarius* expression plasmids, respectively. Cells were cultivated at 37 °C and 180 rpm in LB medium supplemented, where appropriate, with 100 µg mL⁻¹ ampicillin or 50 µg mL⁻¹ kanamycin.

Plasmids for the expression of β-galactosidase LacS (SSO_3019) from *Saccharolobus solfataricus* were derived from pSVAaraFX-*lacS*-CtSS (van der Kolk et al. 2020). Promoter regions corresponding to *P_gdhA_* (upstream of *saci_0155*), *P_hsp20_* (upstream of *saci_0922*), *P_sac7d_* (upstream of *saci_0064*) and *P_glyc_* (upstream of *saci_2033*) were amplified by PCR using primers introducing *SacII* and *NcoI* restriction sites and cloned upstream of *lacS* by restriction and ligation. The pentose-inducible *P_ara_* construct was derived from the parental pSVAaraFX-*lacS*-CtSS vector. For the control plasmid pBS-*P_empty_-lacS*-CtSS without promoter, *lacS* was amplified via PCR and cloned into pSVAaraFX-*lacS*-CtSS using the restriction sites *SacII* and *XhoI*, thereby removing the *P_ara_* promoter. Correct plasmid construction was confirmed by sequencing.

For heterologous production of TreT from *Thermoproteus tenax*, constructs containing the native *orfY-treT* gene arrangement (*ttx_0218-ttx_0217*) were generated. An internal *XhoI* restriction site in *orfY* was removed by overlap-extension PCR using the primerpairs Fw/Rev orfY 1 and 2 (Supplementary Table S2). The modified *orfY* and a *S. acidocaldarius* codon-optimized *treT* gene (BioCat, Heidelberg, Germany) were then amplified and joined by an overlap-extension PCR. The resulting *orfY-treT* fragment was introduced into the respective expression vectors by restriction cloning, replacing *lacS*. A promoterless control construct was generated by cloning the *orfY-treT* fragment into the corresponding vector backbone lacking the promoter region. Correct plasmid construction was confirmed by sequencing. Plasmids and strains are listed in Supplementary Table 1, and oligonucleotides and restriction enzymes used for cloning are listed in Supplementary Table 2.

### Transformation of *S. acidocaldarius*

Competent *S. acidocaldarius* MW00G cells were prepared as described previously (Schmerling et al. 2025). Cells were transformed with 200–400 ng methylated plasmid DNA by electroporation using a Gene Pulser Xcell system (Bio-Rad, Munich, Germany) at 2,000 V, 600 Ω and 25 µF in 0.5-mm electroporation cuvettes. Immediately after electroporation, cells were transferred to 950 µL recovery medium containing 1% (w/v) sucrose, 20 mM β-alanine/malate buffer (pH 4.5) and 10 mM MgSO₄ and incubated at 76 °C for 45 min to 4 h (Wagner et al. 2012). Cells were subsequently plated on Brock basal salt medium solidified with 0.6% (w/v) Gelrite and supplemented with 0.1% (w/v) N-Z-amine and 0.2% (w/v) sucrose. Plates were incubated at 76 °C for 5–7 days.

### Heterologous expression of LacS

Following transformation, single colonies were used to inoculate 8 mL Brock basal salt medium supplemented with 0.1% (w/v) N-Z-amine and 0.2% (w/v) sucrose and cultivated at 76 °C and 140 rpm for 3–4 days to an *OD_600_* of approximately 0.6–1.0. Presence of the expression plasmids was verified via colony PCR and respective cultures were used to inoculate precultures containing either 10 mM PG or 0.1% (w/v) N-Z-amine and 0.2% (w/v) D-xylose. PG-grown precultures were used for subsequent expression experiments with PG and CG, whereas N-Z-amine/D-xylose-grown precultures were used for expression experiments under the corresponding complex growth condition.

Precultures were grown to an *OD_600_* of 0.6–1.0 and used to inoculate 50 mL expression cultures to an initial *OD_600_* of 0.05. Expression cultures contained Brock basal salt medium supplemented with either 10 mM PG, 10 mM CG, or 0.1% (w/v) N-Z-amine and 0.2% (w/v) D-xylose. Cultures were incubated at 76 °C and 140 rpm, and growth was monitored by *OD_600_* measurements. For *P_ara_*-controlled expression, when grown with PG or CG, D-arabinose was added to the medium to a final concentration of 0.05% (w/v) at *OD_600_* 0.3-0.4.

Cells grown on PG or CG were harvested at an *OD_600_* of approximately 0.6, whereas cells grown on N-Z-amine/D-xylose were harvested at an *OD_600_* of 0.8–1.0. For enzyme-activity measurements, 4 mL culture was collected; an additional 2 mL was collected for SDS-PAGE and immunoblot analysis. Cells were harvested by centrifugation at 10,000 × *g* for 10 min at 4 °C, and pellets were stored at −80 °C until further analysis.

### Heterologous expression of *T. tenax* TreT

For heterologous production of *T. tenax* TreT, *S. acidocaldarius* MW00G was transformed with plasmids containing the *T. tenax orfY-treT* gene arrangement (*ttx_0218-ttx_0217*) under control of *P_ara_* and *P_glyc_*, respectively. Successful transformation was confirmed by colony PCR. Precultures were grown in 50 mL Brock basal salt medium containing 10 mM PG and used to inoculate 50 mL expression cultures containing 10 mM CG to an initial *OD_600_* of 0.05. Cultures were incubated at 76 °C and 140 rpm and growth was monitored by *OD_600_* measurements. *P_ara_* controlled expression was induced by supplementation with 0.05% (w/v) D-arabinose to the medium at *OD_600_* 0.3-0.4. At an *OD_600_* of approximately 0.6, 4 mL culture was collected for determination of TreT activity and 2 mL for SDS-PAGE and immunoblot analysis. Cells were harvested by centrifugation at 10,000 × *g* for 10 min at 4 °C, and pellets were stored at −80°C until further analysis.

### Preparation of cell extracts

Cell pellets obtained from 4 mL culture were resuspended in 800 µL of 50 mM sodium phosphate buffer (pH 6.5) containing 50 mM NaCl and transferred to tubes containing 0.1-mm glass beads (Benchmark Scientific, NJ, USA). Cells were disrupted using a Precellys 24 tissue homogenizer (Bertin Technologies, Montigny-le-Bretonneux, France) at 6,500 × *g* for 20 s. Disruption was repeated twice, with 1 min cooling intervals on ice. Cell debris was removed by centrifugation at 20,000 × *g* for 40 min at 4 °C, and the resulting supernatant was used as the soluble cell extract. Protein concentrations were determined using the Bradford assay (Zor and Selinger 1996).

For determination of TreT activity, 500 µL soluble cell extract was additionally dialyzed for 2 h at 4 °C against 50 mM sodium phosphate buffer (pH 7.5) containing 10 mM DTT using a Mini Dialysis Kit with an 8 kDa molecular-weight cutoff (Cytiva, Marlborough, MA, USA).

### Determination of LacS activity

β-Galactosidase activity was determined using 4-nitrophenyl β-D-galactopyranoside (pNPG) as substrate. Assays were performed at 70 °C in 96-well plates using a Synergy H1 microplate reader (Agilent, Santa Clara, CA, USA). Reaction mixtures contained 10 µL soluble cell extract, 1 mM pNPG and 50 mM sodium phosphate buffer (pH 6.5) in a total volume of 200 µL. Reaction mixtures without substrate were preincubated at 70 °C for 20 min, after which pNPG was added automatically under shaking to initiate the reaction. Formation of 4-nitrophenol (pNP) was monitored at 410 nm for 60 min at 60-s intervals.

Initial linear reaction rates were calculated from the linear portion of the reaction curve and quantified using a pNP calibration curve ranging from 0 to 0.7 mM measured under the same conditions. Specific LacS activity was calculated relative to the total soluble protein concentration of the respective cell extract. One unit (U) of β-galactosidase activity was defined as the amount of enzyme catalyzing the conversion of 1 µmol pNPG min⁻¹ under the assay conditions. Purified LacS was assayed under identical conditions using 0.5 µg protein per reaction.

### Determination of TreT activity

TreT activity in soluble cell extracts was determined using a discontinuous assay measuring UDP formation during trehalose synthesis from UDP-glucose and D-glucose. Dialyzed cell extract was incubated in a total reaction volume of 200 µL containing 10 mM D-glucose, 10 mM UDP-glucose, 20 mM MgCl₂ and 50 mM HEPES-KOH (pH 7.0). Reactions contained 100 µL dialyzed cell extract, corresponding to approximately 0.05–0.25 mg mL⁻¹ total protein, and were incubated at 70 °C and 600 rpm in a ThermoMixer (Eppendorf, Hamburg, Germany). Reactions were initiated by addition of UDP-glucose, and samples were collected after 0, 30, and 60 min to verify linear product formation. Samples were immediately transferred to ice to terminate the reaction.

UDP formation was quantified using a coupled pyruvate kinase/lactate dehydrogenase (PK/LDH) indicator reaction. The indicator assay contained 2 mM phosphoenolpyruvate, 0.7 mM NADH, 10 mM MgCl₂, 2.8 U PK, 5.6 U LDH, and 50 mM HEPES (pH 7.0) in a total volume of 200 µL. 50 µL of the primary TreT reaction was used per indicator reaction, which was performed at 37 °C. UDP formation was calculated from NADH consumption using an NADH calibration curve ranging from 0 to 0.7 mM. One unit (U) of TreT activity was defined as the amount of enzyme catalyzing the conversion of 1 µmol UDP-glucose min⁻¹ under the assay conditions. Purified TreT-containing protein preparations were assayed under identical conditions using 1 µg protein per reaction.

### Purification of recombinant proteins

For determination of the specific activities of the purified recombinant proteins, LacS and TreT-containing preparations were produced in *S. acidocaldarius* MW00G using *P_ara_*-controlled expression constructs. Cells were cultivated in 250 mL Brock basal salt medium supplemented with 0.1% (w/v) N-Z-amine and 0.2% (w/v) D-xylose at 76 °C and 140 rpm to an *OD_600_* of approximately 1 and harvested by centrifugation at 7,000 × *g* for 15 min at 4 °C.

Cell pellets were resuspended in 50 mM Tris-HCl (pH 8.0) containing 250 mM NaCl at a ratio of 3 mL buffer per gram wet cell pellet and disrupted by sonication on ice (3 × 5 min, 60% amplitude, 0.5 s⁻¹). Cell debris was removed by centrifugation at 20,000 × *g* for 45 min at 4 °C. The supernatant was filtered through a 0.45-µm polyvinylidene fluoride membrane and applied to a Strep-Tactin XT 4Flow column (IBA Lifesciences, Göttingen, Germany). Recombinant proteins were purified according to the manufacturer’s instructions.

The proportion of recombinant protein in the total soluble protein fraction was estimated from the specific activity measured in the cell extract relative to the specific activity of the corresponding purified recombinant protein determined under identical assay conditions according to Equation (6):

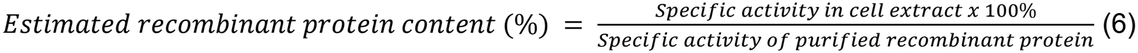

Values therefore represent activity-based estimates rather than direct quantitative measurements of recombinant protein abundance.

### SDS-PAGE and immunoblotting

For comparison of recombinant protein production under the different expression conditions, cell pellets corresponding to 2 mL culture were resuspended in 50 mM Tris-HCl (pH 7.5) containing 0.5% (v/v) Triton X-100 and normalized to a theoretical *OD_600_* of 10. Samples were mixed with 4× SDS-PAGE loading buffer containing 200 mM Tris-HCl, 400 mM DTT, 8% (w/v) SDS, 6 mM bromophenol blue, and 4.3 M glycerol and heated at 95 °C for 5 min. Approximately 30 µg protein per sample was separated by 12% SDS-PAGE.

For immunoblotting, proteins were transferred to a 0.45-µm PVDF membrane using 50 mM Tris, 40 mM glycine, 0.1% (w/v) SDS, and 20% (v/v) ethanol as transfer buffer in a Trans-Blot Turbo system (Bio-Rad, Munich, Germany) at 25 V and 0.5–1 A for 25 min. Membranes were blocked overnight at 4 °C with 0.2% (w/v) Tropix I-BLOCK in TBS-T (20 mM Tris-HCl (pH 7.5), 500 mM NaCl and 0.05% (v/v) Tween 20).

Membranes were incubated for 1–2 h at room temperature with Strep-Tactin-HRP conjugate (1:25,000; IBA Lifesciences, Göttingen, Germany) in TBS-T containing 0.2% I-BLOCK. After washing, chemiluminescent signals were developed using Clarity Western ECL Substrate (Bio-Rad) and recorded using a FUSION FX imaging system (Vilber Lourmat, Eberhardzell, Germany).

### Statistical analysis

Data analysis and visualization were performed using Graph Pad Prism v.8.0.1 and v.10.4.0 (GraphPad Software, Inc., San Diego, California, USA) and Microsoft® Excel® Version 2108 (Microsoft Corporation, Redmond, WA, USA). For bioreactor runs normality of *µ_max_* and yields was assessed using the Shapiro–Wilk test (α = 0.05), followed by an unpaired Welch’s *t*-tests for statistical analysis (*P* < 0.05).

Chromatograms were processed using Chromeleon 7.3.2 MUe (Thermo Fisher Scientific Inc., Waltham, MA, USA), and metabolite concentrations were calculated based on linear calibration curves from defined standard solutions. The goodness of fit was assessed via the coefficient of determination (R^2^).

## RESOURCE AVAILABILITY

### Lead contact

Further information and requests for resources and reagents should be directed to, and will be fulfilled by, the lead contact Bettina Siebers

### Materials availability

Plasmids and strains generated in this paper are available upon request from the lead contact. This study did not generate additional new unique reagents.

### Data and code availability

All data are available in the main text or the supplementary materials.

### Author contributions

C.G-S. and C.R.: Conceptualization, Data Curation, Formal Analysis, Investigation, Methodology, Validation, Visualization, Writing – original draft. L.K.: Investigation and Writing – review and editing. X.Z.: Investigation. J.Q.: Conceptualization, Funding Acquisition, Project Administration, Resources, Supervision, Writing – review and editing. M.D.: Resources, Supervision and Writing – review and editing. C.B. and O.S.: Conceptualization, Data Curation, Funding Acquisition, Methodology, Project Administration, Resources, Supervision, Validation and Writing – review and editing. BS: Conceptualization, Data Curation, Funding Acquisition, Methodology, Project Administration, Resources, Supervision, Validation, Writing – original draft and Writing – review and editing.

## Acknowledgements

This work was supported by the German Federal Ministry of Education and Research (BMBF) through the project HotAcidFACTORY (*Sulfolobus acidocaldarius* as a novel thermoacidophilic bio-factory; grant no. 031B0848A to B.S. and C.B.) under the National Bioeconomy Strategy (Microbial Biofactories for Industrial Bioeconomy—Novel Platform Organisms for Innovative Products and Sustainable Bioprocesses), and by the Volkswagen Foundation through the project HotCircularity (Harnessing thermophilic Archaea for production of biodegradable alternatives to microplastics from biodiesel waste byproducts), funded under the initiative “Circularity with Recycled and Biogenic Resources – Collaborative Projects” (grants 9D824/0071899-00 to B.S. and C.B. and 9E785/0071899-01 to O.S.). This research has received funding from FWF Cluster of Excellence COE 17, Circular Bioengineering (Funding DOI: 10.55776/COE17). For open access purposes, the author has applied a CC BY public copyright license to any author accepted manuscript version arising from this submission. (O.S.). We acknowledge support by the Open Access Publication Fund of the University of Duisburg-Essen.

## Declaration of interests

The authors declare no competing financial interest.

## Supplemental information

Supplemental information associated with this article is available.

## Notes

### Competing Interest Statement

The authors have declared no competing interest.

## References

Abdelrahman, Asmaa A., and Muhammad A. Abo El-Khair. 2025. ’Advanced Biodiesel Production: Feedstocks, Technologies, Catalysts, Challenges, and Environmental Impacts’, Journal of Environmental Chemical Engineering, 13: 114966.

Attarbachi, T., M. Kingsley, and V. Spallina. 2024. ’Experimental Scale-Up and Technoeconomic Assessment of Low-Grade Glycerol Purification from Waste-Based Biorefinery’, Ind Eng Chem Res, 63: 4905–17.

Bansod, Yash, Kamran Ghasemzadeh, and Carmine D’Agostino. 2025. ’Techno-economic assessment of biodiesel-derived crude glycerol purification processes’, RSC Sustainability, 3: 2605–18.

Berkner, S., A. Wlodkowski, S. V. Albers, and G. Lipps. 2010. ’Inducible and constitutive promoters for genetic systems in *Sulfolobus acidocaldarius*’, Extremophiles, 14: 249–59.

Bhattacharyya, Aniket, Mostak Ahmed, Ridhima Wadhwa, Sakshi Aggarwal, Ananda Mustafiz, and Gobinath Rajagopalan. 2022. ’High Production of *Trametes cinnabarina* Laccase (*lac1*) by Suspended and Immobilized Cells of Recombinant *Pichia pastoris* from Crude Glycerol’, Waste and Biomass Valorization, 13: 2149–68.

Bhowmick, A., K. Bhakta, M. Roy, S. Gupta, J. Das, S. Samanta, S. Patranabis, and A. Ghosh. 2023. ’Heat shock response in *Sulfolobus acidocaldarius* and first implications for cross-stress adaptation’, Res Microbiol: 104106.

Bianchi, G., A. Pessina, D. Ami, S. Signorelli, M. de Divitiis, A. Natalello, M. Lotti, L. Brambilla, S. Brocca, and M. Mangiagalli. 2024. ’Sustainable production of a biotechnologically relevant β-galactosidase in *Escherichia coli* cells using crude glycerol and cheese whey permeate’, Bioresour Technol, 406: 131063.

Bost, J., A. Recalde, B. Waßmer, A. Wagner, B. Siebers, and S. V. Albers. 2023. ’Application of the endogenous CRISPR-Cas type I-D system for genetic engineering in the thermoacidophilic archaeon *Sulfolobus acidocaldarius*’, Front Microbiol, 14: 1254891.

Bräsen, Christopher, Dominik Esser, Bernadette Rauch, and Bettina Siebers. 2014. ’Carbohydrate Metabolism in Archaea: Current Insights into Unusual Enzymes and Pathways and Their Regulation’, 78: 89–175.

Buono, Camila M., Martín N. Gatti, Francisco Pompeo, and Gerardo F. Santori. 2026. ’Crude glycerol purification from biodiesel production: a comparative review, techno-economic and environmental aspects’, Chemical Engineering Research and Design, 233: 506–28.

Chatzifragkou, A., D. Dietz, M. Komaitis, A. P. Zeng, and S. Papanikolaou. 2010. ’Effect of biodiesel-derived waste glycerol impurities on biomass and 1,3-propanediol production of *Clostridium butyricum* VPI 1718’, Biotechnol Bioeng, 107: 76–84.

Chen, Xian-zhong, Kang-ming Tian, Dan-dan Niu, Wei Shen, Govender Algasan, Suren Singh, and Zheng-xiang Wang. 2014. ’Efficient bioconversion of crude glycerol from biodiesel to optically pured-lactate by metabolically engineered *Escherichia coli*’, Green Chem., 16: 342–50.

Gallo, G., P. Imbimbo, and M. Aulitto. 2024. ’The Undeniable Potential of Thermophiles in Industrial Processes’, Int J Mol Sci, 25.

Hermann-Krauss, C., M. Koller, A. Muhr, H. Fasl, F. Stelzer, and G. Braunegg. 2013. ’Archaeal production of polyhydroxyalkanoate (PHA) co- and terpolyesters from biodiesel industry-derived by-products’, Archaea, 2013: 129268.

Joshua Chijioke, J., Robert Dahl, I. Benke Peter, and D. Keasling Jay. 2011. ’Absence of Diauxie during Simultaneous Utilization of Glucose and Xylose by *Sulfolobus acidocaldarius*’, Journal of Bacteriology, 193: 1293–301.

Julian Quehenberger, Andreas Albersmeier, Holger Glatzel, Matthias Hackl, Jörn Kalinowski, Oliver SpadiutJulian Quehenberger, Andreas Albersmeier, Holger Glatzel, Matthias Hackl, Jörn Kalinowski, Oliver Spadiut. 2019. ’A Defined Cultivation Medium for *Sulfolobus acidocaldarius*’, Journal of Biotechnology, 301: 56–67.

Kalera, Karishma, Rachel Liu, Juhyeon Lim, Rasangi Pathirage, Daniel H. Swanson, Ulysses G. Johnson, Alicyn I. Stothard, Jae Jin Lee, Anne W. Poston, Peter J. Woodruff, Donald R. Ronning, Hyungjin Eoh, and Benjamin M. Swarts. 2024. ’Targeting *Mycobacterium tuberculosis* Persistence through Inhibition of the Trehalose Catalytic Shift’, ACS Infectious Diseases, 10: 1391–404.

Korozi, E., V. Tsagou, I. Kefalogianni, G. Markou, D. Antonopoulos, L. Chakalis, Y. Kotzamanis, and I. Chatzipavlidis. 2022. ’Continuous Culture of *Auxenochlorella protothecoides* on Biodiesel Derived Glycerol under Mixotrophic and Heterotrophic Conditions: Growth Parameters and Biochemical Composition’, Microorganisms, 10.

Kouril, Theresa, Melanie Zaparty, Jeannette Marrero, Henner Brinkmann, and Bettina Siebers. 2008. ’A novel trehalose synthesizing pathway in the hyperthermophilic Crenarchaeon *Thermoproteus tenax*: the unidirectional TreT pathway’, Arch Microbiol, 190: 355–69.

Kriechbaum, R., L. Kronlachner, A. Limbeck, J. Kopp, and O. Spadiut. 2024. ’Towards a circular economy - Repurposing side streams from the potato processing industry by *Chlorella vulgaris*’, J Environ Manage, 366: 121796.

Kumar, Lalit R., Sravan Kumar Yellapu, R. D. Tyagi, and Xiaolei Zhang. 2019. ’A review on variation in crude glycerol composition, bio-valorization of crude and purified glycerol as carbon source for lipid production’, Bioresource Technology, 293: 122155.

Kumar, P., S. Ray, S. K. Patel, J. K. Lee, and V. C. Kalia. 2015. ’Bioconversion of crude glycerol to polyhydroxyalkanoate by *Bacillus thuringiensis* under non-limiting nitrogen conditions’, Int J Biol Macromol, 78: 9–16.

Kuschmierz, L., A. Wagner, C. Schmerling, T. Busche, J. Kalinowski, C. Bräsen, and B. Siebers. 2024. ’5’-untranslated region sequences enhance plasmid-based protein production in *Sulfolobus acidocaldarius*’, Front Microbiol, 15: 1443342.

Lewis, April M, Alejandra Recalde, Christopher Bräsen, James A Counts, Phillip Nussbaum, Jan Bost, Larissa Schocke, Lu Shen, Daniel J Willard, Tessa E F Quax, Eveline Peeters, Bettina Siebers, Sonja-Verena Albers, and Robert M Kelly. 2021. ’The biology of thermoacidophilic archaea from the order Sulfolobales’, FEMS Microbiology Reviews, 45.

Li, H. H., J. Wu, J. Q. Liu, Q. Z. Wu, R. L. He, Z. H. Cheng, J. L. Lv, W. Q. Lin, J. Wu, D. F. Liu, and W. W. Li. 2023. ’Nonsterilized Fermentation of Crude Glycerol for Polyhydroxybutyrate Production by Metabolically Engineered *Vibrio natriegens*’, ACS Synth Biol.

Li, Qing, Bing Huang, Qiaofei He, Jingxian Lu, Xun Li, Zhimin Li, Hui Wu, and Qin Ye. 2018. ’Production of succinate from simply purified crude glycerol by engineered *Escherichia coli* using two-stage fermentation’, Bioresources and Bioprocessing, 5: 41.

Ng, Hui-Suan, Cheng-Yung Chang, Chao-An Chiu, and John Chi-Wei Lan. 2026. ’Metabolic engineering of *Ralstonia eutropha* for enhanced poly(3-hydroxybutyrate) production from crude glycerol’, Bioresource Technology, 441: 133531.

O’Neill, Mara K., Brent F. Piligian, Claire D. Olson, Peter J. Woodruff, and Benjamin M. Swarts. 2017. ’Tailoring trehalose for biomedical and biotechnological applications’, Pure and Applied Chemistry, 89: 1223–49.

Parker, Hadyn L., Ruben M. F. Tomás, Christopher M. Furze, Collette S. Guy, and Elizabeth Fullam. 2020. ’Asymmetric trehalose analogues to probe disaccharide processing pathways in mycobacteria’, Organic & Biomolecular Chemistry, 18: 3607–12.

Patel, Girishchandra B., and G. Dennis Sprott. 1999. ’Archaeobacterial Ether Lipid Liposomes (Archaeosomes) as Novel Vaccine and Drug Delivery Systems’, Critical Reviews in Biotechnology, 19: 317–57.

Pekarsky, A., S. Mihalyi, M. Weiss, A. Limbeck, and O. Spadiut. 2020. ’Depletion of Boric Acid and Cobalt from Cultivation Media: Impact on Recombinant Protein Production with *Komagataella phaffii*’, Bioengineering (Basel), 7.

Quehenberger, Julian, Lu Shen, Sonja-Verena Albers, Bettina Siebers, and Oliver Spadiut. 2017. ’Sulfolobus – A Potential Key Organism in Future Biotechnology’, 8.

Rastädter, K., D. J. Wurm, O. Spadiut, and J. Quehenberger. 2020. ’The Cell Membrane of *Sulfolobus spp*.-Homeoviscous Adaption and Biotechnological Applications’, Int J Mol Sci, 21.

Rastädter, K., D. J. Wurm, O. Spadiut, and J. Quehenberger. 2021. ’Physiological Characterization of *Sulfolobus acidocaldarius* in a Controlled Bioreactor Environment’, Int J Environ Res Public Health, 18.

Rastädter, Kerstin, David J. Wurm, Oliver Spadiut, and Julian Quehenberger. 2023. ’kLa based scale-up cultivation of the extremophilic archaeon *Sulfolobus acidocaldarius*: from benchtop to pilot scale’, Frontiers in Bioengineering and Biotechnology, 11.

Rausch, C., S. Kittler, P. Mayer, M. Schittmayer, and O. Spadiut. 2026. ’Using coffee waste as feedstock for continuous cultivation of *Sulfolobus acidocaldarius*’, Bioresour Technol: 134693.

Saini, Mukesh, Ze Win Wang, Chung-Jen Chiang, and Yun-Peng Chao. 2017. ’Metabolic engineering of *Escherichia coli* for production of n-butanol from crude glycerol’, Biotechnology for Biofuels, 10: 173.

Schmerling, C., C. Schroeder, X. Zhou, J. Bost, B. Waßmer, S. Ninck, T. Busche, L. Montero, F. Kaschani, O. J. Schmitz, J. Kalinowski, M. Kaiser, S. V. Albers, C. Bräsen, and B. Siebers. 2025. ’An unusual glycerol-3-phosphate dehydrogenase in *Sulfolobus acidocaldarius* elucidates the diversity of glycerol metabolism across Archaea’, Commun Biol, 8: 539.

Schmerling, Christian, Xiaoxiao Zhou, Paul E. Görs, Stephan Köstlbacher, Till Kessenbrock, David Podlesainski, David Sybers, Kun Wang, Ann-Christin Lindås, Jacky L. Snoep, Eveline Peeters, Markus Kaiser, Thijs J.G. Ettema, Sven W. Meckelmann, Christopher Bräsen, and Bettina Siebers. 2024. ’De novo synthesis of fatty acids in Archaea via an archaeal fatty acid synthase complex’, bioRxiv: 2024.07.05.601840.

Schocke, Larissa, Christopher Bräsen, and Bettina Siebers. 2019. ’Thermoacidophilic Sulfolobus species as source for extremozymes and as novel archaeal platform organisms’, Current Opinion in Biotechnology, 59: 71–77.

Scott, K. A., S. A. Williams, and T. J. Santangelo. 2021. ’*Thermococcus kodakarensis* provides a versatile hyperthermophilic archaeal platform for protein expression’, *Methods Enzymol*, 659: 243–73. Sedlmayr, V., J. Quehenberger, D. Wurm, M. Gynther, R. Vieth, V. Dürr, P. Gesse, O. Spadiut, G. Fricker, and P. Uhl. 2025. ’Archaeosomal nanocarriers improve pharmacokinetics and bioavailability of vancomycin after oral administration’, Eur J Pharm Sci, 212: 107159.

Sedlmayr, Viktor Laurin, Silvia Schobesberger, Sarah Spitz, Peter Ertl, David Johannes Wurm, Julian Quehenberger, and Oliver Spadiut. 2024. ’Archaeal ether lipids improve internalization and transfection with mRNA lipid nanoparticles’, European Journal of Pharmaceutics and Biopharmaceutics, 197: 114213.

Straub, C. T., J. A. Counts, D. M. N. Nguyen, C. H. Wu, B. M. Zeldes, J. R. Crosby, J. M. Conway, J. K. Otten, G. L. Lipscomb, G. J. Schut, M. W. W. Adams, and R. M. Kelly. 2018. ’Biotechnology of extremely thermophilic archaea’, FEMS Microbiol Rev, 42: 543–78.

Tsirigka, A., E. Theodosiou, S. I. Patsios, A. Tsoureki, A. Andreadelli, E. Papa, A. Aggeli, A. J. Karabelas, and A. M. Makris. 2023. ’Novel evolved *Yarrowia lipolytica* strains for enhanced growth and lipid content under high concentrations of crude glycerol’, Microb Cell Fact, 22: 62.

Urbanek, B. L., D. C. Wing, K. S. Haislop, C. J. Hamel, R. Kalscheuer, P. J. Woodruff, and B. M. Swarts. 2014. ’Chemoenzymatic synthesis of trehalose analogues: rapid access to chemical probes for investigating mycobacteria’, Chembiochem, 15: 2066–70.

van der Kolk, N., A. Wagner, M. Wagner, B. Wassmer, B. Siebers, and S. V. Albers. 2020. ’Identification of XylR, the Activator of Arabinose/Xylose Inducible Regulon in *Sulfolobus acidocaldarius* and Its Application for Homologous Protein Expression’, Front Microbiol, 11: 1066.

Venkataramanan, K. P., J. J. Boatman, Y. Kurniawan, K. A. Taconi, G. D. Bothun, and C. Scholz. 2012. ’Impact of impurities in biodiesel-derived crude glycerol on the fermentation by *Clostridium pasteurianum* ATCC 6013’, Appl Microbiol Biotechnol, 93: 1325–35.

Vidakovic, I., K. Kornmueller, D. Fiedler, J. Khinast, E. Fröhlich, G. Leitinger, C. Horn, J. Quehenberger, O. Spadiut, and R. Prassl. 2024. ’Archaeosomes for Oral Drug Delivery: From Continuous Microfluidics Production to Powdered Formulations’, Pharmaceutics, 16.

Viktor Sedlmayr, Christina Horn, David Johannes Wurm, Oliver Spadiut, Julian Quehenberger. 2023. ’Archaeosomes facilitate storage and oral delivery of cannabidiol’, International Journal of Pharmaceutics, 645.

Wagner, M., L. Shen, A. Albersmeier, N. van der Kolk, S. Kim, J. Cha, C. Bräsen, J. Kalinowski, B. Siebers, and S. V. Albers. 2018. ’Sulfolobus acidocaldarius Transports Pentoses via a Carbohydrate Uptake Transporter 2 (CUT2)-Type ABC Transporter and Metabolizes Them through the Aldolase-Independent Weimberg Pathway’, Appl Environ Microbiol, 84.

Wagner, M., M. van Wolferen, A. Wagner, K. Lassak, B. H. Meyer, J. Reimann, and S. V. Albers. 2012. ’Versatile Genetic Tool Box for the Crenarchaeote *Sulfolobus acidocaldarius*’, Front Microbiol, 3: 214.

Wagner, M., A. Wagner, X. Ma, J. C. Kort, A. Ghosh, B. Rauch, B. Siebers, and S. V. Albers. 2014. ’Investigation of the *malE* promoter and MalR, a positive regulator of the maltose regulon, for an improved expression system in *Sulfolobus acidocaldarius*’, Appl Environ Microbiol, 80: 1072–81.

Wang, K., D. Sybers, H. R. Maklad, L. Lemmens, C. Lewyllie, X. Zhou, F. Schult, C. Brasen, B. Siebers, K. Valegard, A. C. Lindas, and E. Peeters. 2019. ’A TetR-family transcription factor regulates fatty acid metabolism in the archaeal model organism *Sulfolobus acidocaldarius*’, Nat Commun, 10: 1542.

Wang, X. L., J. J. Zhou, S. Liu, Y. Q. Sun, and Z. L. Xiu. 2022. ’In situ carbon dioxide capture to co-produce 1,3-propanediol, biohydrogen and micro-nano calcium carbonate from crude glycerol by Clostridium butyricum’, Biotechnol Biofuels Bioprod, 15: 91.

Weber, Katherine R., Zoe Chu, Haley Desai, Nicholas Cox, Dragan Simovic, and Julie A. Maupin-Furlow. 2026. ’Microbial conversion of biodiesel waste for carotenoid production’, Frontiers in Bioengineering and Biotechnology, Volume 14 - 2026.

Yoshida, N., R. Takase, Y. Sugahara, Y. Nambu, and W. Hashimoto. 2022. ’Direct production of polyhydroxybutyrate and alginate from crude glycerol by *Azotobacter vinelandii* using atmospheric nitrogen’, Sci Rep, 12: 8032.

Zhang, X., R. F. Helm, E. L. McCoy, F. Zhao, M. Wang, Y. Li, S. Lansing, H. Huang, and Z. Wang. 2025. ’Identification and Mitigation of Inhibitory Substances Contained in High-Salinity Crude Glycerol Generated from Biodiesel Production for Polyhydroxyalkanoate Synthesis by *Haloferax mediterranei*’, ACS Sustain Chem Eng, 13: 16403–12.

Zor, T., and Z. Selinger. 1996. ’Linearization of the Bradford protein assay increases its sensitivity: theoretical and experimental studies’, Anal Biochem, 236: 302–8.

