## Supplemental tables and figures for "Valorizing biodiesel-derived crude glycerol through a thermoacidophilic archaeal cell factory"

**Supplementary Table 1 | Strains and Plasmids used in this study.**

| **Strain** | **Genotype or description** | **Source** |
| --- | --- | --- |
| MW00G | *Sulfolobus acidocaldarius* strain; glycerol adapted strain for growth and heterologous expression | (Schmerling et al. 2025) |
| DH5α | *Escherichia coli* strain; plasmid construction | Hanahan, USA |
| ER1821 | *Escherichia coli* strain; plasmid methylation | New England Biolabs |
| **Plasmids** | | |
| pSVAaraFX-*lacS*-CtSS | Expression of *Saccharolobus solfataricus lacS* under control of $P_{ara}$ in *S. acidocaldarius* | (van der Kolk et al. 2020) |
| pBS-$P_{glyc}$-*lacS*-CtSS | Expression of *lacS* under control of $P_{glyc}$ in *S. acidocaldarius* | This study |
| pBS-$P_{gdhA}$-*lacS*-CtSS | Expression of *lacS* under control of $P_{gdhA}$ in *S. acidocaldarius* | This study |
| pBS-$P_{hsp20}$-*lacS*-CtSS | Expression of *lacS* under control of $P_{hsp20}$ in *S. acidocaldarius* | This study |
| pBS-$P_{sac7d}$-*lacS*-CtSS | Expression of *lacS* under control of $P_{sac7d}$ in *S. acidocaldarius* | This study |
| pBS-$P_{empty}$-*lacS* | Control plasmid with *lacS* without promoter in *S. acidocaldarius* | This study |
| pBS-$P_{ara}$-*ttx_0218-0217*-CtSS | Expression of the *Thermoproteus tenax orfY-treT* operon under control of $P_{ara}$ in *S. acidocaldarius* | This study |
| pBS-$P_{glyc}$-*ttx_0218-0217*-CtSS | Expression of the *T. tenax orfY-treT* operon under control of $P_{glyc}$ in *S. acidocaldarius* | This study |
| pBS-$P_{hsp20}$-*ttx_0218-0217*-CtSS | Expression of the *T. tenax orfY-treT* operon under control of $P_{hsp20}$ in *S. acidocaldarius* | This study |
| *pBS*-$P_{empty}$-*ttx_0218-0217-CtSS* | Control plasmid with *T. tenax orfY-treT* without promoter in *S. acidocaldarius* | This study |

**Supplementary Table 2 | Sequences of oligonucleotides used in this study.** Restriction sites are marked in red and underlined. Mutated bps are highlighted and underlined.

| ORFs | Name | Sequences |
|---|---|---|
| ***Saci_2033* promoter** | **Fw Pglyc (*SacII*)** | GCAT CCGCGG GCTATGTTTATTGTTTCCACTTTTCATAC |
| | **Rev Pglyc (*NcoI*)** | GTCA CCATGG CATTTTATCCATTTCTATT |
| ***Saci_0155* promoter** | **Fw PgdhA (*SacII*)** | ATT CCGCGG GAATTGAGTTTCTTAGGTAATAAC |
| | **Rev PgdhA (*NcoI*)** | GCG CCATGG TTTATCCAAGTAATTCTTCTC |
| ***Saci_0922* promoter** | **Fw Phsp20 (*SacII*)** | ATTCCGCGGGAGTTAATGGAACCAATAAATCATGATG |
| | **Rev Phsp20 (*NcoI*)** | ATA CCATGG GTTGGTCACCGGTAAGATTTTTG |
| ***Saci_0064* promoter** | **Fw Psac7d (*SacII*)** | ATT CCGCGG TACGGCCCCTCACTATAAC |
| | **Rev Psac7d** | GCG CCATGG TAGGTCAAGTTATCTTACGATATTG |
| ***Sso_lacS* (*Pempty* control)** | **Fw Pempty lacS (*SacII*)** | CGAT CCGCGG CCATGGCTTACTCATTTCC |
| | **Rev Pempty lacS (*XhoI*) (*NcoI*)** | CGTACCGCGG CTCGAG GTGCCTTAATG |
| ***Ttx_0218*** | **Fw orfY 1 (*NcoI*)** | GTCA CCATGG GAGCCGATCTTGACTC |
| | **Rev orfY 1** | TCGTCCGCCCTAGGCTC**C**AGCACCGCGAGG |
| | **Fw orfY 2** | CCTCGCGGTGCT**G**GAGCCTAGGGCGGACGA |
| | **Rev orfY 2 (*XhoI*)** | GTCACTCGAGTAACAAGGCCCTCTCCAGCG |
| | **Rev orfY** | GAATTCAACGTATCTCTCTATCATAACAAGGCCCTCTC<br>CAGCGTC |
| | **Fw orfY, no promoter (*SacII*)** | CGAT CCGCGG CCATGGGAGCCGATCTTG |
| ***Ttx_0217*** | **Fw TreT** | GACGCTGGAGAGGGCCTTGTTATGATAGAGAGATACGT<br>TGAATTC |
| | **Rev TreT (*XhoI*)** | GACTCTCGAGTGGTGCACTATGTCTTC |
| ***Ttx_0218-0217* ($P_{empty}$ control)** | **Fw orfY, $P_{empty}$ (*SacII*)** | CGATCCGCGGCCATGGGAGCCGATCTTG |
| **Colony PCR/Plasmid sequencing** | **Fw cPCR** | GTCGGAACAGGAGAGCG |
| **Colony PCR/Plasmid sequencing** | **Rev cPCR** | CCATTTAATAGTTTGTATGGTCTACCC |

**Supplementary Table 3 | Effect of promoter selection and growth condition on recombinant LacS production and growth of *S. acidocaldarius* MW00G.** Expression cultures were grown with 10 mM crude glycerol (CG), 10 mM pure glycerol (PG), or 0.1% (w/v) N-Z-amine and 0.1% (w/v) D-xylose. Cultures were harvested at an $OD_{600}$ of approximately 0.6, and samples were normalized to the same $OD_{600}$ prior to crude-extract preparation to ensure comparable biomass input. LacS activity was determined in crude cell extracts using pNPG at 70 °C and expressed as specific activity (U $mg^{-1}$ total protein). The LacS content in total cellular protein was estimated from the specific activity of the crude extract relative to that of purified LacS (66.6 U $mg^{-1}$ at 70 °C, this study). Maximum specific growth rates ($\mu_{max}$) and maximum cell densities, defined as the highest $OD_{600}$ reached during cultivation, were determined from the corresponding growth curves. Where indicated (*), *Para* expression was induced by addition of 0.05% (w/v) D-arabinose during logarithmic growth at an $OD_{600}$ of 0.3–0.4. Data are presented as mean ± SD of three biological replicates (n = 3).

| Promoter | Specific LacS activity in crude extracts [U $mg^{-1}$ total protein] | | | Estimated LacS content [% of total cellular protein] | | | Growth rate $\mu_{max}$ [$h^{-1}$] | | | Maximum cell density [Abs at 600 nm] | | |
|---|---|---|---|---|---|---|---|---|---|---|---|---|
| | **CG** | **PG** | **N-Z-amine + D-xylose** | **CG** | **PG** | **N-Z-amine + D-xylose** | **CG** | **PG** | **N-Z-amine + D-xylose** | **CG** | **PG** | **N-Z-amine + D-xylose** |
| $P_{glyc}$ | 0.56 ± 0.02 | 0.35 ± 0.15 | 1.49 ± 0.13 | 0.84 ± 0.02 | 0.52 ± 0.23 | 2.23 ± 0.20 | 0.021 ± 2 x $10^{-3}$ | 0.013 ± 6 x $10^{-4}$ | 0.09 ± 2 x $10^{-3}$ | 0.81 ± 0.16 | 0.81 ± 0.18 | 2.02 ± 0.2 |
| $P_{ara}$ | 0.28 ± 0.03 | 0.17 ± 0.02 | 1.47 ± 0.21 | 0.42 ± 0.05 | 0.26 ± 0.02 | 2.21 ± 0.31 | 0.021 ± 1 x $10^{-3}$ | 0.021 ± 6 x $10^{-4}$ | 0.077 ± 2 x $10^{-4}$ | 0.73 ± 0.03 | 0.98 ± 0.06 | 1.89 ± 0.02 |
| $P_{ara}$ with D-arabinose induction* | 0.62 ± 0.12 | 0.83 ± 0.04 | 3.08 ± 0.18 | 0.92 ± 0.18 | 1.25 ± 0.06 | 4.62 ± 0.27 | 0.02 ± 1 x $10^{-3}$ | 0.019 ± 1 x $10^{-4}$ | 0.074 ± 2 x $10^{-3}$ | 0.69 ± 0.08 | 0.95 ± 0.02 | 2.22 ± 0.17 |
| $P_{gdhA}$ | 0.11 ± 0.04 | 0.09 ± 0.02 | 1.33 ± 0.39 | 0.16 ± 0.06 | 0.13 ± 0.03 | 1.99 ± 0.59 | 0.017 ± 2 x $10^{-3}$ | 0.02 ± 5 x $10^{-4}$ | 0.062 ± 1 x $10^{-3}$ | 0.85 ± 0.08 | 1.02 ± 0.04 | 1.47 ± 0.52 |
| $P_{hsp20}$ | 0.24 ± 0.04 | 0.48 ± 0.08 | 2.08 ± 0.25 | 0.35 ± 0.05 | 0.72 ± 0.12 | 3.13 ± 0.37 | 0.016 ± 8 x $10^{-3}$ | 0.019 ± 0.001 | 0.045 ± 2 x $10^{-3}$ | 0.92 ± 0.36 | 1.02 ± 0.04 | 1.43 ± 0.25 |
| $P_{sac7d}$ | 0.24 ± 0.14 | 0.25 ± 0.10 | 2.28 ± 0.84 | 0.36 ± 0.21 | 0.37 ± 0.16 | 3.42 ± 1.26 | 0.012 ± 2 x $10^{-3}$ | 0.016 ± 3 x $10^{-4}$ | 0.045 ± 1 x $10^{-3}$ | 0.57 ± 0.09 | 0.89 ± 0.1 | 1.4 ± 0.15 |

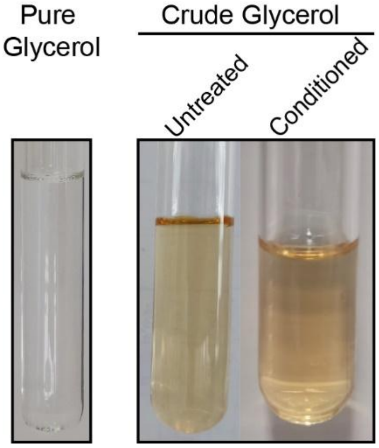


**Supplementary Figure 1 | Appearance of pure glycerol and crude glycerol before and after pretreatment.** Representative images of pure glycerol (PG), untreated crude glycerol (CG), and conditioned CG after two consecutive phase-separation steps. For each separation step, CG was incubated overnight in a separatory funnel until a glycerol-rich lower phase and a hydrophobic upper phase had formed. The lower glycerol-rich phase was collected without disturbing the upper phase. After the second separation step, the resulting glycerol-rich fraction was used for cultivation experiments.

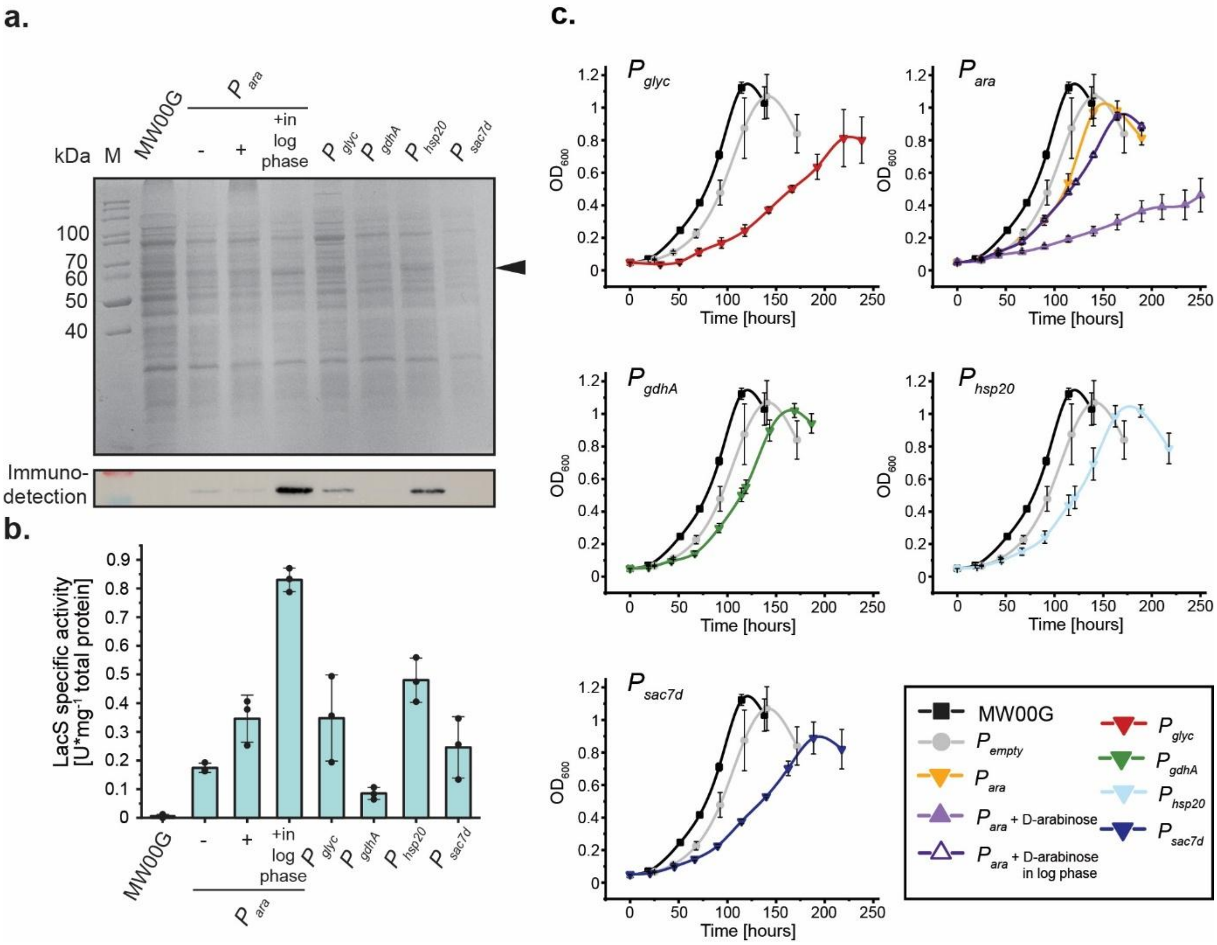



**Supplementary Figure 2 | Effect of promoter selection on β-galactosidase expression and growth of *S. aciodcaldarius* MW00G on pure glycerol.** All strains were grown on Brock´s basal medium with 10 mM pure glycerol. Cell cultures with $P_{ara}$ plasmids were grown without D-arabinose (-) or 0.05% (w/v) D-arabinose was added either directly after inoculation ($P_{ara}$ (+) D-arabinose) or after reaching $OD_{600}$ ~ 0.3 ($P_{ara}$ (+) D-arabinose in log phase). **(a)** Coomassie-stained gel after SDS-PAGE and immunodetection of C-terminally Twin-Strep-tagged LacS in cell lysates from *S. acidocaldarius* expressing *lacS* under control of the different promotors. The arrow indicates the expected size of the C-terminal tagged LacS (60 kDa) in the gel. *S. acidocaldarius* MW00G without plasmid served as reference (MW00G). All cell samples were adjusted to $OD_{600}$ = 10, and 15 µL lysate was applied to the SDS-PAGE. The immunodetection was performed using an α-Strep-tag HRP conjugate. **(b)** β-galactosidase activity in crude extracts of glycerol grown cells was quantified in a continuous assay at 70 °C with pNPG as substrate, monitoring pNP formation at 410 nm. The specific activity is shown in U $mg^{-1}$ total protein. **(c)** Growth of the parent strain MW00G and cells containing a control plasmid ($P_{empty}$) without promoter or expression plasmids with selected promotors. The symbols and color code used is explained in the bottom right panel. The SDS-PAGE and immunoblot in (a) are representative of three biological replicates. Data in (b) and (c) represent three biological replicates ($n$ = 3). Error bars indicate SD; individual data points are shown in (b).

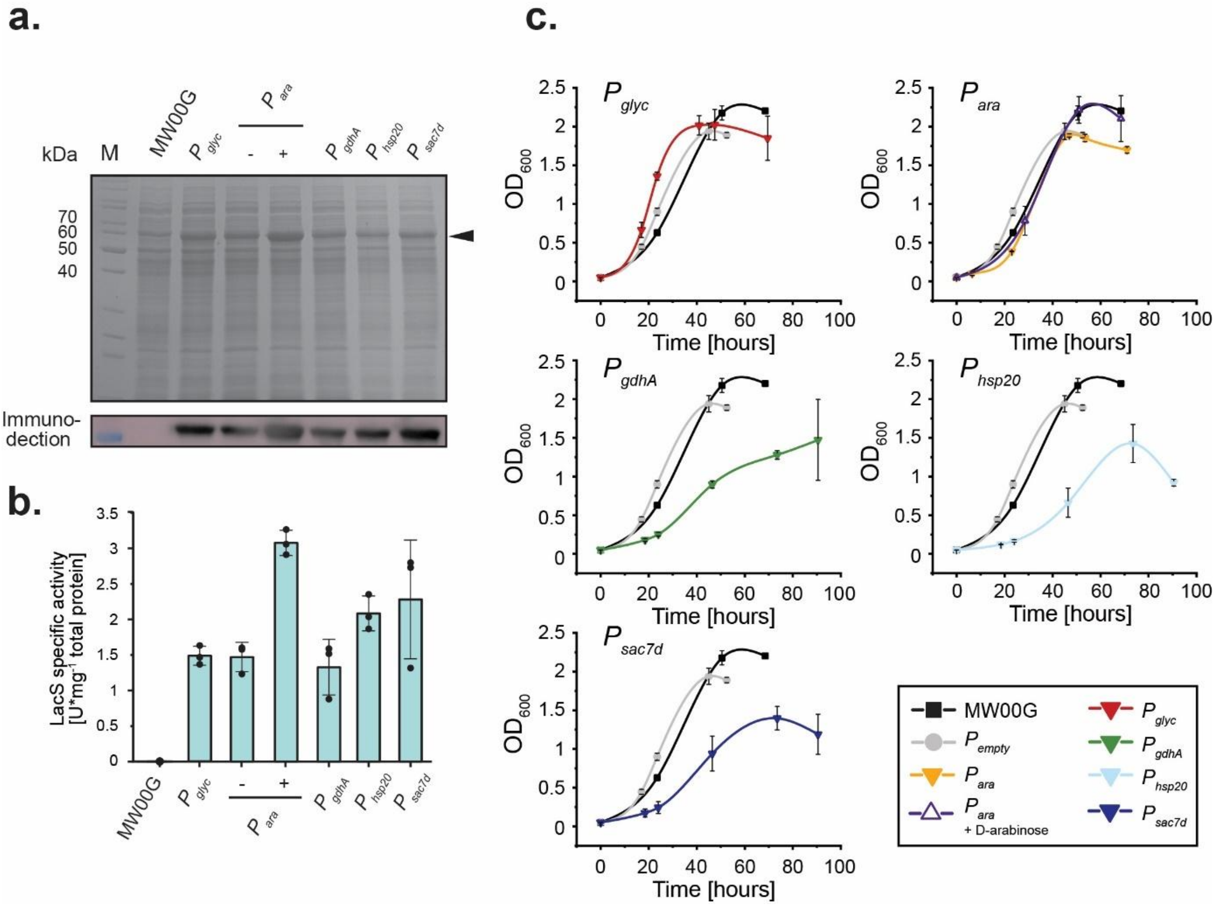


**Supplementary Figure 3 | Effect of promoter selection on β-galactosidase expression and growth of *S. aciodcaldarius* MW00G on N-Z-amine and D-xylose.** All strains were grown on Brock´s basal medium with 0.1% (w/v) N-Z-amine and 0.2% (w/v) D-xylose. Cell cultures with $P_{ara}$ plasmids were grown with (+) and without (-) the presence of 0.05% (w/v) D-arabinose. **(a)** Coomassie-stained gel after SDS-PAGE and immunodetection of C-terminally Twin-Strep-tagged LacS in cell lysates from *S. acidocaldarius* expressing *lacS* under control of the different promotors. The arrow indicates the expected size of the C-terminal tagged LacS (60 kDa) in the gel. *S. acidocaldarius* MW00G served as reference (MW00G). All cell samples were adjusted to $OD_{600}$ = 10, and 15 µL lysate was applied to the SDS-PAGE. The immunodetection was performed using an α-Strep-tag HRP conjugate. **(b)** β-galactosidase activity in crude extracts of cells grown on N-Z-amine and D-xylose was quantified in a continuous assay at 70 °C with pNPG as substrate, monitoring pNP formation at 410 nm. The specific activity is shown in U mg$^{-1}$ total protein. **(c)** Growth of the parent strain MW00G and cells containing a control plasmid ($P_{empty}$) without promoter or expression plasmids with selected promotors. The symbols and color code used is explained in the bottom right panel. The SDS-PAGE and immunoblot in (a) are representative of three biological replicates. Data in (b) and (c) represent three biological replicates ($n$ = 3). Error bars indicate SD; individual data points are shown in (b).

### References


Schmerling, C., C. Schroeder, X. Zhou, J. Bost, B. Waßmer, S. Ninck, T. Busche, L. Montero, F. Kaschani, O. J. Schmitz, J. Kalinowski, M. Kaiser, S. V. Albers, C. Bräsen, and B. Siebers. 2025. 'An unusual glycerol-3-phosphate dehydrogenase in *Sulfolobus acidocaldarius* elucidates the diversity of glycerol metabolism across Archaea', *Commun Biol*, 8: 539.

van der Kolk, N., A. Wagner, M. Wagner, B. Wassmer, B. Siebers, and S. V. Albers. 2020. 'Identification of XylR, the Activator of Arabinose/Xylose Inducible Regulon in *Sulfolobus acidocaldarius* and Its Application for Homologous Protein Expression', *Front Microbiol*, 11: 1066.
